# Adult Beige Fat Is Derived from the Reactivation of a Thyroid Hormone-Dependent Early Developmental Program

**DOI:** 10.64898/2026.12.14.767084

**Authors:** Zeran Lin, Jingyi Chi, Mengle Shao, Megan J. Ritter, Matthew R. Paul, Thomas S. Carroll, Pablo E. Morales, Qianbin Zhang, Tao Tong, Lishu Yue, Ruijie Xiang, Yue Liu, Aarthi V. Maganti, Jiaqi Wang, Luiza Rachel Pinheiro de Carvalho, Emmanuel Flores-Espinoza, Noelia M. Boldizsar, Zahraa Hotait, Colleen K. Hadley, William Barr, Anthony N. Hollenberg, Rana K. Gupta, Paul Cohen

## Abstract

Beige fat cells are specialized energy-burning adipocytes with anti-obesity and anti-diabetes properties in mice and humans^1^. Despite being described as a distinct cell type over a decade ago^2^, their developmental origin remains unresolved. Compelling evidence supports two routes of beige adipocyte formation: phenotypic conversion of white adipocytes^3,4^ and differentiation of dedicated precursors^5,6^. However, how these processes are related remains unclear. Here we use *in vivo* lineage tracing, whole-mount tissue imaging, and single-cell transcriptomics to propose a model that unifies these routes. We show that adult cold-induced beige adipocytes are predominantly derived from thermogenic fat cells that emerge during early postnatal life in a developmentally programmed manner. These early postnatal beige adipocytes revert to a white adipocyte-like phenotype as animals mature but retain chromatin features of their prior thermogenic state that may facilitate rapid reactivation upon cold exposure. We further define PDGFRB+/ICAM1+/IL1R1+ preadipocytes as likely precursors of beige adipocytes and demonstrate that postnatal thyroid hormone signaling is required for beige adipocyte development. Together, our data establish a comprehensive model of beige adipocyte ontogeny, regulated by spatial and temporal cues within the tissue niche. Our findings provide new opportunities for mechanism-based approaches to harness beige adipocytes to improve metabolic health.

## Introduction

Beige adipocytes are thermogenic fat cells that emerge within white adipose tissue, particularly in response to cold temperature. Their ability to enhance energy expenditure and improve metabolic health has been linked to a reduced risk of obesity, type 2 diabetes, and cardiovascular disease in both rodents and humans^1^. Understanding the origin and development of beige adipocytes could provide valuable insights into thermogenic fat formation and identify novel strategies to combat obesity and associated metabolic diseases.

Despite extensive study over the past decade, the fundamental nature of how beige adipocytes emerge, as well as the identity of their precursor cells, remains unresolved. Active beige adipocytes have been described to arise either from conversion of existing white-like adipocytes (i.e., transdifferentiation), representing a phenotypic variation of mature white adipocytes^3,4,7^, or from the *de novo* differentiation of a distinct precursor population, such as vasculature-associated cells^2,5,6,8,9^ (Extended Data Fig. 1a). While both pathways are supported by existing data, it has been unclear how beige adipocytes can simultaneously represent an alternative cell state to terminally differentiated white adipocytes and a distinct adipocyte cell type originating from a separate precursor source – two identities that appear difficult to reconcile.

Here we employ multiple lineage tracing models with temporal control to address this question. We discover that postnatal beige adipocytes contribute to the preponderance of adult beige adipocytes that emerge in response to cold exposure. We further demonstrate that *Pdgfrb*+ precursor cells develop into postnatal beige adipocytes, and blocking adipogenesis from this population prevents beige adipocyte formation. Single-cell transcriptomic profiling of developing iWAT further refined our definition of postnatal beige precursors from a heterogeneous population of *Pdgfrb*+ cells to a subset of cells that express *Pdgfrb*, *Icam1*, and *Il1r1*. Moreover, by evaluating spatial and temporal cues, we demonstrate that beige adipocyte development from ICAM1+/IL1R1+ cells depends on a postnatal surge in thyroid hormone, and that inducing hypothyroidism during this critical developmental window abolishes beige adipogenesis.

## Results

### The link between postnatal and adult beige adipocytes

Recent work from our group and others has identified beige adipocytes, marked by the expression of Uncoupling Protein 1 (UCP1) and other thermogenic genes, that appear to spontaneously emerge in mouse inguinal white adipose tissue (iWAT) during the early postnatal period, even without sympathetic activity (e.g., thermoneutral environmental temperature or sympathetic denervation)^10–12^. These UCP1+ beige adipocytes can be detected through immunostaining and gene expression analysis in iWAT as early as postnatal day 10 (P10), with their numbers increasing until 3 to 4 weeks of age. However, UCP1 immunoreactivity and thermogenic gene expression decline thereafter, becoming virtually undetectable by around 5 weeks of age^10^. Remarkably, the spatial distribution of postnatal beige adipocytes closely mirrors that of cold-induced beige adipocytes in adults^10,13^. This striking similarity in localization pattern led us to hypothesize that postnatal beige adipocytes may persist into adulthood and serve as the dominant source of adult inducible beige fat.

We first investigated whether postnatal beige adipocytes persist into adulthood using the Ucp1-mTmG mouse model (*Ucp1-Cre*; *ROSA^mT/mG^*), which permanently labels cells that previously expressed *Ucp1* with membrane-bound GFP. We examined UCP1 and GFP signals in iWAT from 10-week-old Ucp1-mTmG mice housed lifelong at thermoneutrality (30 °C), a condition that prevents any cold-induced beige adipocyte formation and allows only the development of postnatal beige adipocytes, which form independent of cold stress^10^. By performing Adipo-Clear and whole-tissue imaging^14^, we found that adipocytes in both the inguinal and dorsolumbar regions appear to be unilocular, characteristic of the classical morphology of white adipocytes (Extended Data Fig. 1b-d). We did not observe any UCP1+ cells, but did see a substantial number of GFP+ adipocytes in the inguinal region of iWAT, consistent with findings at room temperature^11^ (Extended Data Fig. 1c,d). This observation indicates that the GFP+ adipocytes were once *Ucp1*+, suggesting they may have originated during the postnatal stage.

To more precisely evaluate our hypothesis, we restricted labeling of *Ucp1*-expressing cells to the early developmental stage using a “Tet-on” lineage tracing model with temporal control, termed the Ucp1-Chaser mouse model (*Ucp1-rtTA*^15^; *TRE-Cre*; *ROSA^mT/mG^*) (Extended Data Fig. 2a). By administering doxycycline during the early developmental window, we labeled *Ucp1*-expressing cells from that period with membrane-bound GFP. Any GFP+ cells observed in adult animals would thus come from postnatal *Ucp1*-expressing beige adipocytes. To label postnatal beige adipocytes, we provided a doxycycline-containing diet to nursing Ucp1-Chaser females and their progeny (control and Ucp1-Chaser) housed at room temperature from embryonic day 14 (E14) to P35, a time frame that spans the rise and fall of postnatal UCP1 expression. After this period, we switched to a regular chow diet without doxycycline and raised the mice until they reached adulthood (Fig. 1a).

**Figure 1.**
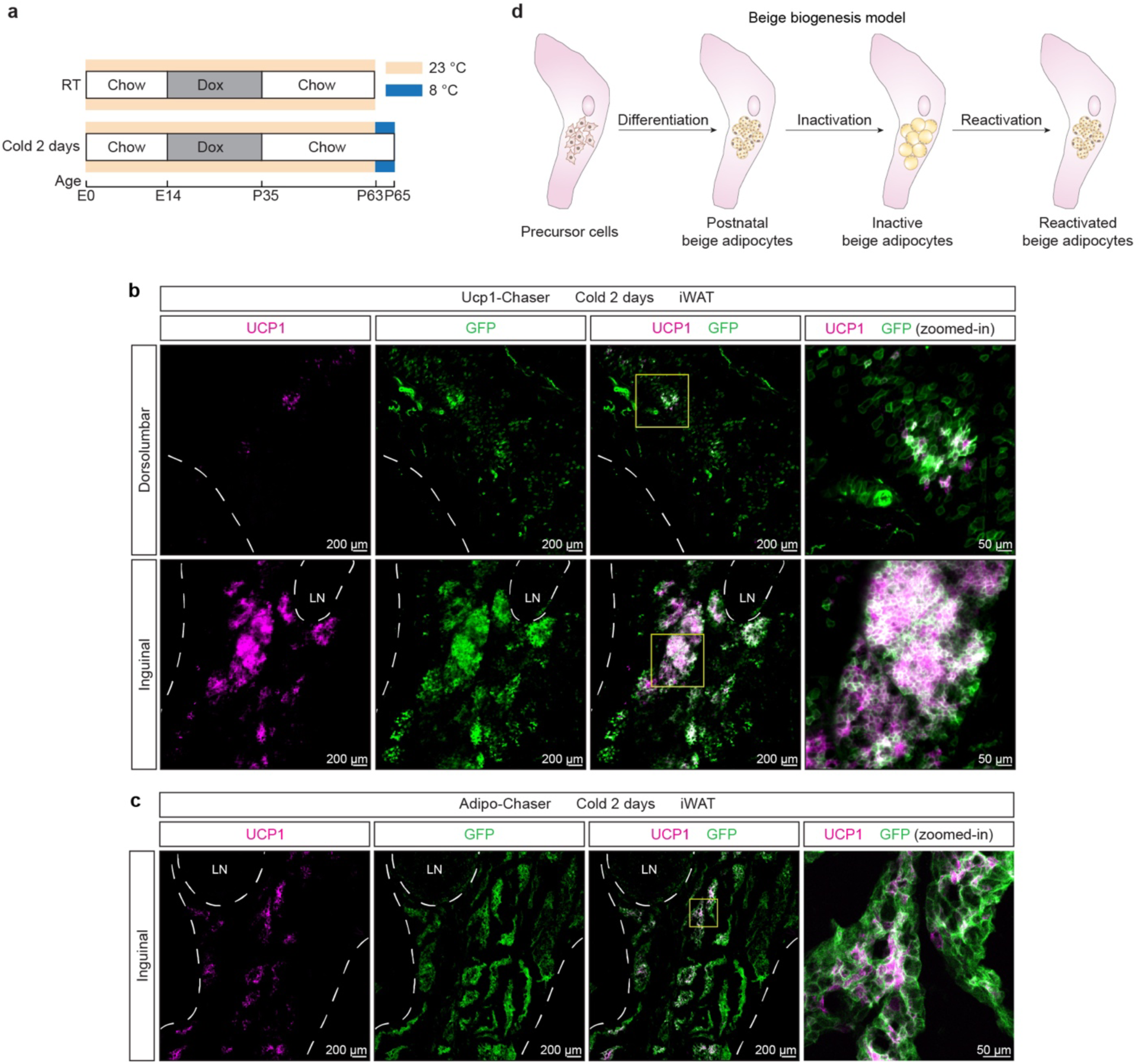
Cold-inducible beige adipocytes are mainly derived from postnatal beige adipocytes. **(a)** Ucp1-Chaser or Adipo-Chaser nursing females and their pups were fed a doxycycline (DOX)-containing chow diet (600 mg/kg) from E14 to P35, followed by a regular chow diet. At 9 weeks of age, control, Ucp1-Chaser, or Adipo-Chaser mice were either kept at room temperature (RT) as controls or exposed to cold temperature (8 °C) for 2 days. **(b)** Whole-mount immunostaining for UCP1 (magenta) and GFP (green) in the dorsolumbar (top) and inguinal (bottom) regions of iWAT from Ucp1-Chaser mice exposed to 2 days of cold. Representative maximum intensity projections (MIP) of 30 µm z-stacks are shown. **(c)** Immunostaining for UCP1 and GFP in sectioned inguinal region of iWAT from Adipo-Chaser mice exposed to cold for 2 days. MIPs of 25 µm z-stacks are shown, except for the zoomed-in image, which is shown as an optical section. Scale bars for all images are indicated. In (b) and (c), yellow squares indicate the regions shown in the zoomed-in view (rightmost panels). White dashed lines indicate tissue boundaries. LN, lymph node. **(d)** Schematic representation of our proposed model for beige adipocyte developmental stages.

We performed immunohistological analysis of iWAT from 9-week-old Ucp1-Chaser mice that were housed at room temperature. While UCP1 signal was undetectable, we found that substantial GFP signal persisted in the inguinal region (Extended Data Fig. 2b). These results confirm that doxycycline induction during early development of the Ucp1-Chaser mice effectively labels postnatal beige adipocytes with GFP, which remains visible even after the thermogenic program has been inactivated in adult animals.

We next investigated whether GFP+ adipocytes, which expressed UCP1 during the postnatal period, can be reactivated in adulthood by cold exposure and potentially contribute to adult cold-induced beige adipocytes. To test this, we exposed adult control and Ucp1-Chaser mice, which had been treated with a doxycycline diet from E14 to P35, to cold (8 °C) for two days (Fig. 1a). Remarkably, 76% of UCP1+ beige adipocytes that developed following 2 days of cold exposure exhibited membrane-bound GFP signal (Fig. 1b and Extended Data Fig. 2c,d). Since GFP expression was induced exclusively during the early developmental period through doxycycline treatment, the presence of both GFP and UCP1 in these adipocytes indicates that the same postnatal beige adipocytes re-express UCP1 upon cold exposure. The presence of a small number of UCP1+ adipocytes that lack GFP signal is likely due to either *de novo* differentiation from precursors or incomplete labeling efficiency of the Ucp1-Chaser model.

As a complementary approach, we employed the previously described Adipo-Chaser fate mapping model (*Adipoq-rtTA*^5^; *TRE-Cre*; *ROSA^mT/mG^*), which labels mature adipocytes expressing *Adipoq* with GFP during a defined period of doxycycline treatment (Extended Data Fig. 2e). While this model lacks specificity for beige adipocytes, it achieves nearly complete labeling of all mature adipocytes^5^. After doxycycline treatment from E14 to P35, we exposed Adipo-Chaser mice to cold for 2 days at 9 weeks of age (Fig. 1a). Strikingly, 98% of UCP1+ adipocytes were labeled with GFP, confirming that these cold-induced beige adipocytes were pre-formed during the postnatal period (Fig. 1c and Extended Data Fig. 2f,g).

Together, these results support the conclusion that, during short-term cold exposure, beige adipocytes are recruited predominantly from pre-existing mature adipocytes rather than through *de novo* adipogenesis, with a major contribution coming from a postnatal thermogenic population that is reactivated in adulthood.

### Dormant beige adipocytes retain chromatin features of prior thermogenic activity

Our lineage tracing results suggest a model in which postnatal beige adipocytes become thermogenically inactive during adulthood but remain poised for cold-induced reactivation. A previous study demonstrated that after the cold-induced thermogenic gene program is inactivated upon rewarming, beige adipocytes retain open chromatin near thermogenic and fatty acid oxidation genes, acting as an epigenetic memory of their prior activation^16^. We next investigated whether postnatal beige adipocyte identity is preserved as an epigenetic memory by performing ATAC-seq to profile chromatin accessibility in inactive beige adipocytes^17,18^. We profiled chromatin landscapes of adipocyte nuclei from anatomically distinct regions of iWAT from 5-week-old mice, an age when postnatal beige adipocytes have become thermogenically inactive^10^. Specifically, we compared the inguinal and dorsolateral regions, which predominantly harbor postnatal beige or white adipocytes, respectively (Extended Data Fig. 1b)^10,13^.

Interestingly, we identified 2,942 peaks (20.3% of total peaks) overlapping transcription start sites (TSS) that were differentially accessible between the inguinal and dorsolateral regions (adjusted p-value < 0.05). Of these, 2,898 peaks were enriched in the inguinal region, while only 44 were enriched in the dorsolateral region (Extended Data Fig. 3a). To perform a targeted search, we curated a list of 20 genes reported to be highly enriched in thermogenic adipocytes based on previous literature^19^ and surveyed our dataset for differential accessibility at their loci. Remarkably, we identified peaks overlapping the TSS of 16 out of the 20 thermogenic adipocyte-selective genes, all of which were more accessible in adipocytes from the inguinal region. Among these, 11 of the 16 genes exhibited statistically significant differences (adjusted p-value < 0.05), likely reflecting the thermogenic history of these cells (Extended Data Fig. 3b,c). These data indicate that inactive beige adipocytes possess more accessible chromatin regions overlapping the TSS of key genes involved in thermogenic adipocyte development and function, which may leave these cells poised for reactivation upon cold stimulation. Taken together, our lineage tracing and epigenetic profiling results delineate the developmental trajectory of beige adipocytes: they arise during early postnatal life independent of sympathetic activity, transition to a thermogenically inactive state in adulthood while preserving chromatin features of their thermogenic identity, and reactivate upon cold stimulation to form the majority of cold-induced beige adipocytes in adulthood (Fig. 1d).

### Postnatal beige adipocytes derive from *Pdgfrb*-positive but SM22-negative precursor cells

We next sought to identify the precursor cells that give rise to postnatal beige adipocytes. In adult mice, adipose stromal cells marked by platelet-derived growth factor receptor beta (*Pdgfrb*) contribute to newly formed white adipocytes emerging in association with adult-onset diet-induced obesity. These cells also give rise to a small number of beige adipocytes in iWAT formed following prolonged (> 2 weeks) cold exposure in adulthood^20^. To determine whether postnatal beige adipocytes originate from the same lineage, we performed lineage tracing during the early developmental period using the established *Pdgfrb*-lineage tracing mouse model (“Mural-Chaser” model; *Pdgfrb*-*rtTA*; *TRE-Cre*; *ROSA^mT/mG^*) (Fig. 2a,b)^20^. Doxycycline treatment from E13 to P21 preferentially labeled postnatal beige adipocytes in iWAT. By P21, most postnatal beige adipocytes were GFP+, whereas only a few white adipocytes were labeled (Fig. 2c and Extended Data Fig. 4a). These results demonstrate that a significant portion of postnatal beige adipocytes arise from *Pdgfrb*+ cells.

**Figure 2.**
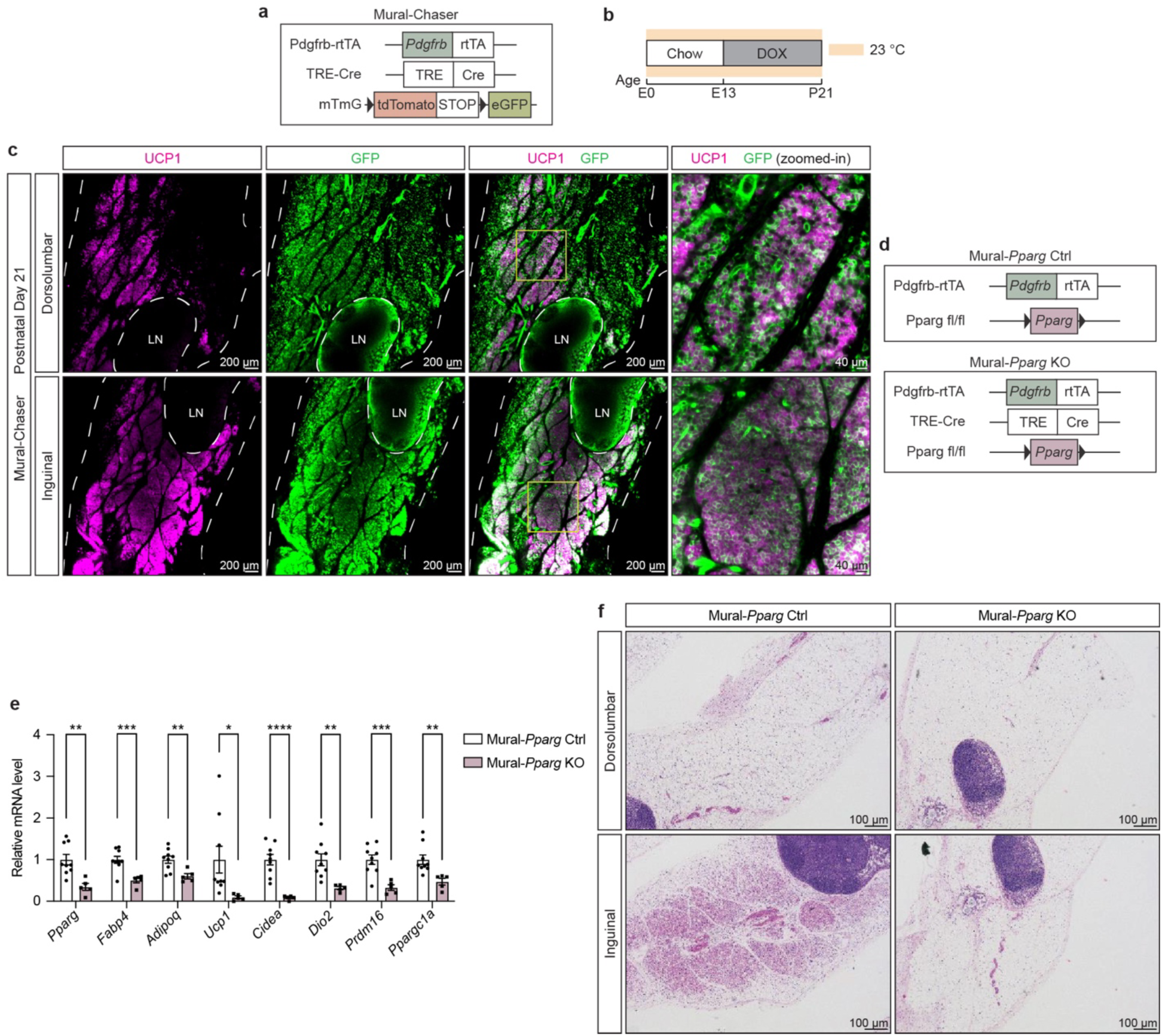
Postnatal beige adipocytes arise from *Pdgfrb+* cells. **(a)** Genetic components of Mural-Chaser mice (*Pdgfrb-rtTA*, *TRE-Cre*, and *ROSA^mT/mG^*). **(b)** Nursing females and pups of Mural-Chaser mice were provided DOX-containing diet from E13 to P21. iWAT was dissected from postnatal Mural-Chaser at P21. **(c)** Representative optical section of the dorsolumbar (top) and inguinal (bottom) regions in iWAT from Mural-Chaser mice, immunolabeled with UCP1 (magenta) and GFP (green). Yellow squares indicate the regions shown in the zoomed-in view (rightmost panels). White dashed lines indicate tissue boundaries. LN, lymph node. **(d)** Genetic components of control and Mural-*Pparg* KO mice (*Pdgfrb-rtTA*, *TRE-Cre,* and *Pparg^fl/fl^*). **(e)** Relative mRNA level of genes involved in adipogenesis (*Pparg*, *Fabp4*, *Adipoq*) and thermogenesis (*Ucp1*, *Cidea*, *Dio2*, *Prdm16*, *Ppargc1a*) in iWAT from control and Mural-*Pparg* KO mice, n = 5-9 mice/group. Data are presented as mean ± SEM and analyzed by Welch’s t-test. *, **, ***, and **** denote P ≤ 0.05, P ≤ 0.01, P ≤ 0.001, and P ≤ 0.0001, respectively. **(f)** Representative hematoxylin and eosin staining of the dorsolumbar (top) and inguinal (bottom) regions in iWAT from control (left) and Mural-*Pparg* KO (right) mice. Scale bars for all images are indicated.

Next, we investigated whether blocking adipogenesis in the *Pdgfrb*+ lineage would prevent these cells from differentiating into postnatal beige adipocytes. To achieve this, we deleted the gene encoding the master transcriptional regulator of adipocyte differentiation, peroxisome proliferator-activated receptor gamma (*Pparg*)^21^, in *Pdgfrb*+ precursor cells from E13 to P21 using the Mural*-Pparg* KO mouse model (*Pdgfrb-rtTA; TRE-Cre; Pparg^fl/fl^*) (Fig. 2b,d)^22^. As anticipated, temporally restricted deletion of *Pparg* in *Pdgfrb*+ cells resulted in a pronounced reduction in thermogenic gene expression (*Ucp1*, *Dio2*, *Cidea*, *Prdm16*, *Ppargc1a*) in iWAT, but not in brown adipose tissue (BAT) or gonadal white adipose tissue (gWAT) (Fig. 2e and Extended Data Fig. 4b,c). Although genes involved in adipogenesis also showed reduced expression, the gross tissue architecture of iWAT remained morphologically intact (Fig. 2f). Importantly, the multilocular cells that typically emerge in the inguinal region of developing iWAT, indicative of postnatal beige adipocytes, were largely absent in Mural*-Pparg* KO mice (Fig. 2f). These results confirm that *Pdgfrb*+ precursor cells are the major source of postnatal beige adipocytes, while another unknown cell type is the main contributor to postnatal white adipocytes.

In adipose tissues, *Pdgfrb* expression is found in mural cells (pericytes and vascular smooth muscle cells) and at varying levels within fibroblast populations^23^. Vascular smooth muscle cells (VSMCs) have been previously described as contributing to newly formed beige adipocytes following prolonged cold stress in adult animals^6,8^. Thus, we next examined whether postnatal beige adipocytes originate from this specific subpopulation of *Pdgfrb*+ cells by employing a specific VSMC lineage tracing model driven by the VSMC marker transgelin or SM22 (*Tagln*). To validate the Tagln-mTmG mouse model (*Tagln*-Cre; *ROSA^mT/mG^*), we co-stained iWAT with GFP and SM22, confirming that all cells expressing endogenous SM22 were marked by GFP (Extended Data Fig. 5a). Surprisingly, at P21, none of the UCP1+ beige adipocytes were GFP+, indicating that postnatal beige adipocytes do not arise from VSMCs (Extended Data Fig. 5b). Additionally, after exposing adult animals to cold stress for 2 days and 1 week, the vast majority of UCP1+ cells remained GFP-negative, with sparse UCP1+ GFP+ cells emerging only after 1 week of cold exposure (Extended Data Fig. 5c). These findings suggest that VSMCs do not contribute to postnatal beige adipocytes but give rise to a small number of newly formed adult beige adipocytes during prolonged cold exposure.

### snRNA-seq reveals *Icam1*-expressing *Pdgfrb*+ cells as postnatal beige adipocyte precursors

Our lineage tracing results from both the *Pdgfrb*+ and SM22+ lineages indicate that a distinct subpopulation of *Pdgfrb*+ cells, other than vascular smooth muscle cells, gives rise to postnatal beige adipocytes. To identify this cell type, we took an unbiased approach by performing single-nucleus RNA sequencing (snRNA-seq) on inguinal and dorsolumbar regions of developing iWAT. We focused on P14 animals, a time when beige adipocytes are actively developing in the inguinal portion of iWAT, to capture relevant cell types, including beige precursors, differentiating beige adipocytes, and mature beige adipocytes. Given the higher abundance of postnatal beige adipocytes in the inguinal compared to the dorsolumbar region^10^, we expected a greater proportion of beige-related cell types in the inguinal region.

We obtained high-quality nuclear transcriptomes from 10,106 inguinal and 11,163 dorsolumbar nuclei. Consistent with previous studies^24,25^, we identified eight major cell types in both regions of iWAT: adipocytes (*Adipoq+*), adipocyte stem and progenitor cells (ASPCs; *Pdgfra+*), VSMCs (*Myh11+*), endothelial cells (*Pecam1+*), immune cells (*Ptprc+*), epithelial cells (*Erbb4*^high^), Schwann cells (*Mpz*+), and proliferating cells (G2M/S phase) (Fig. 3a and Extended Data Fig. 6a,b). As expected, *Pdgfrb* marks multiple clusters, including VSMCs and ASPCs (Fig. 3b and Extended Data Fig. 6c). Since our *in vivo* lineage tracing excluded VSMCs as a source of postnatal beige adipogenesis, we focused on the ASPC and adipocyte clusters to explore their developmental relationship.

**Figure 3.**
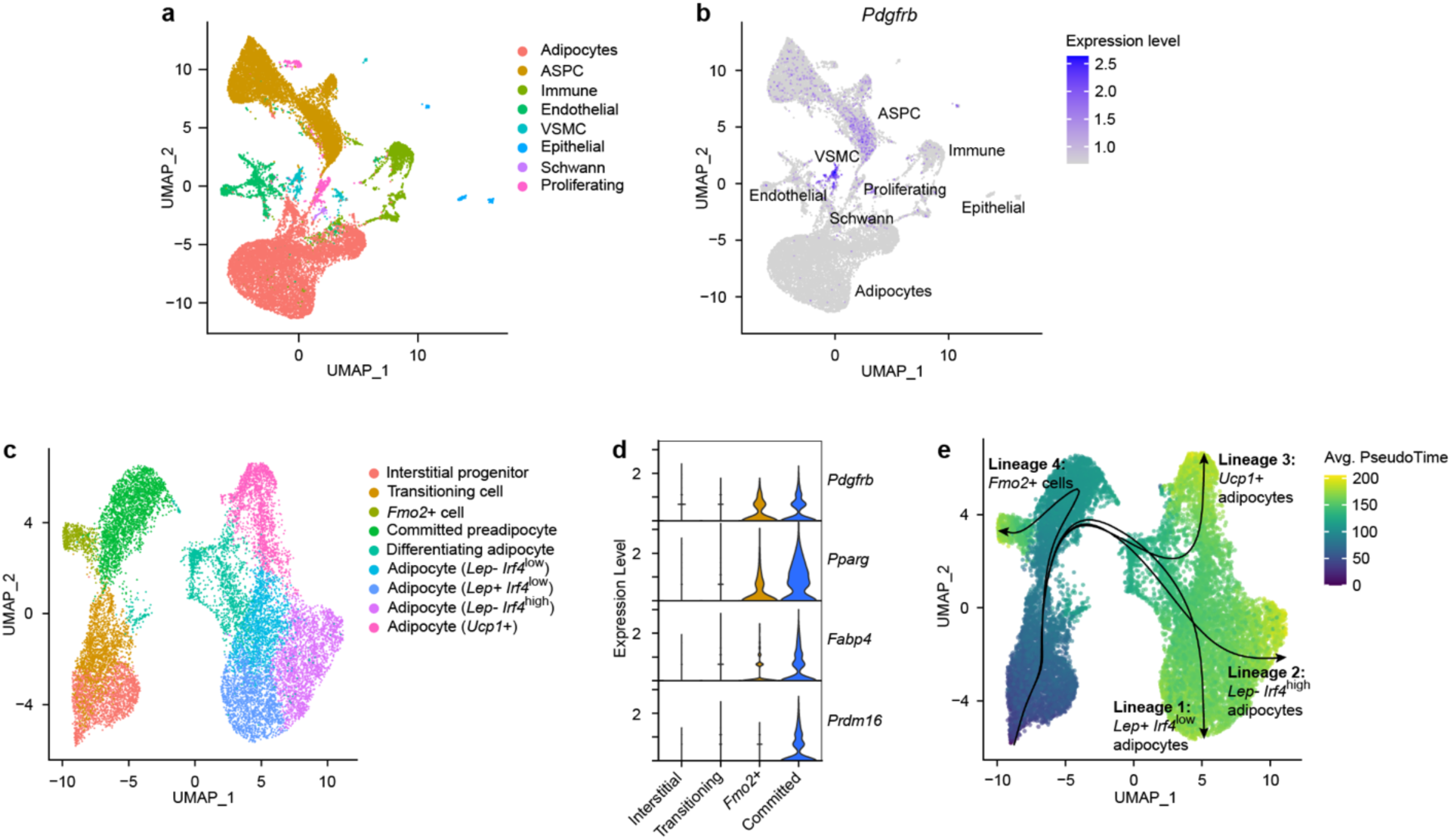
snRNA-seq reveals committed preadipocytes as precursors of postnatal beige adipocytes. **(a)** Uniform manifold approximation and projection (UMAP) embedding of high-quality nuclear transcriptomes from snRNA-seq of iWAT from P14 male mice, with colors indicating identified cell types. **(b)** Feature plot showing sctransform (SCT)-normalized expression of *Pdgfrb* among all nuclei. **(c)** UMAP embedding of adipocytes and adipocyte progenitor and stem cells (ASPC) subclustered from total nuclei. **(d)** Violin plot showing SCT-normalized expression of *Pdgfrb*, *Pparg*, *Fabp4*, and *Prdm16* among the four identified ASPC subtypes. **(e)** Pseudotime trajectories constructed by Slingshot, demonstrating bioinformatically calculated lineage relationships among adipocytes and ASPC subtypes. Colors indicate average pseudotime.

After re-clustering the adipocyte and ASPC populations, we identified five adipocyte subpopulations: one beige adipocyte population (*Ucp1+*), three white adipocyte populations (*Adipoq*+ *Ucp1*-), and a group of differentiating adipocytes that express both ASPC and mature adipocyte markers (*Pdgfra*+ *Adipoq*+) (Fig. 3c, Extended Data Fig. 6d). Consistent with our previous findings, the inguinal region contained a higher proportion of beige adipocytes compared to the dorsolumbar region. *Ucp1*+ beige adipocytes made up 28.9% of the total adipocytes in the inguinal region, compared to 18.8% in the dorsolumbar region.

To identify ASPC subpopulations, we annotated our dataset using a published single-cell RNA-seq (scRNA-seq) dataset profiling and annotating stromal cells in iWAT at P12^26^. Leveraging these published ASPC annotations, we successfully identified previously reported cell types: interstitial progenitor cells (*Dpp4+*), committed preadipocytes (*Icam1*+), and a population suggested to contribute to adipogenesis (*F3+* and *Fmo2*+) in our dataset (Extended Data Fig. 6d,e). However, due to methodological differences between the scRNA-seq performed by Merrick et al. and our snRNA-seq approach, some marker genes were not optimally detected. To refine ASPC classification, we propose additional markers: interstitial progenitor cells (*Dpp4*+), transitioning cells (*Dpp4*+ *Il1r1*+), committed preadipocytes (*Il1r1*+), and the *F3*+ population (*Fmo2*+) (Extended Data Fig. 6f).

To identify potential beige precursor cells, we reasoned that these cells would not only express *Pdgfrb* but also key genes involved in adipocyte differentiation, such as *Pparg* and *Fabp4*, alongside the beige adipocyte master regulator *Prdm16*. Cross-examination of *Pdgfrb*, *Pparg*, *Fabp4*, and *Prdm16* expression revealed that the committed preadipocyte subpopulation was the only cluster that expressed all four genes (Fig. 3d).

We next bioinformatically modeled the developmental trajectories of mature adipocyte types using Slingshot, a pseudotime trajectory analysis method^27^. This identified four lineages stemming from *Dpp4*+ interstitial progenitor cells (Fig. 3e). As described in Merrick et al., we observed that interstitial progenitor cells transitioned into either committed preadipocytes (Lineages 1 to 3) or *Fmo2*+ cells (Lineage 4). Notably, only Lineages 1 to 3 progressed into mature adipocytes. We found that committed preadipocytes gave rise to a population of cells likely to be differentiating adipocytes, which further developed into *Lep+ Irf4*^low^ adipocytes (Lineage 1), *Lep- Irf4*^high^ adipocytes (Lineage 2), or *Ucp1+* beige adipocytes (Lineage 3). Interestingly, both Lineages 1 and 2 passed through the third white adipocyte cluster (*Lep*- *Irf4*^low^), suggesting this cluster may represent an intermediate state from which white adipocytes mature into either *Lep*+ *Irf4*^low^ or *Lep- Irf4*^high^ subtypes. This analysis suggests that committed preadipocytes may be the source for both postnatal white and beige adipocytes.

To validate our snRNA-seq findings, we isolated committed preadipocytes from postnatal iWAT using the previously described marker ICAM1^26^ and assessed the expression of the newly identified marker gene *Il1r1*. As expected, ICAM1+ cells exhibited significantly higher expression of *Icam1* (41.8-fold), *Il1r1* (3.5-fold), *Pparg* (3.3-fold), and *Fabp4* (2.3-fold) compared to ICAM1- cells (Extended Data Fig. 7a). Using flow cytometry, we found that ICAM1 and IL1R1 label largely overlapping populations, with only 4.4% of ICAM1- cells being IL1R1+ while 44.7% of ICAM1+ cells are IL1R1+ (Extended Data Fig. 7b). The presence of ICAM1+IL1R1- cells could either reflect the heterogeneity of ICAM1+ cells or variability in IL1R1 antibody staining quality. Additionally, we observed a significant enrichment of ICAM1+ cells in the inguinal region (36.8% of Lineage-negative) compared to the dorsolateral region (25.7% of Lineage-negative) at P14, likely contributing to the differential abundance of postnatal beige adipocytes in the two regions (Fig. 4a). Interestingly, in 9-week-old mice, when postnatal beige adipocyte formation has ceased, the proportion of ICAM1+ cells in the inguinal region became similar to that in the dorsolateral region (Fig. 4a).

**Figure 4.**
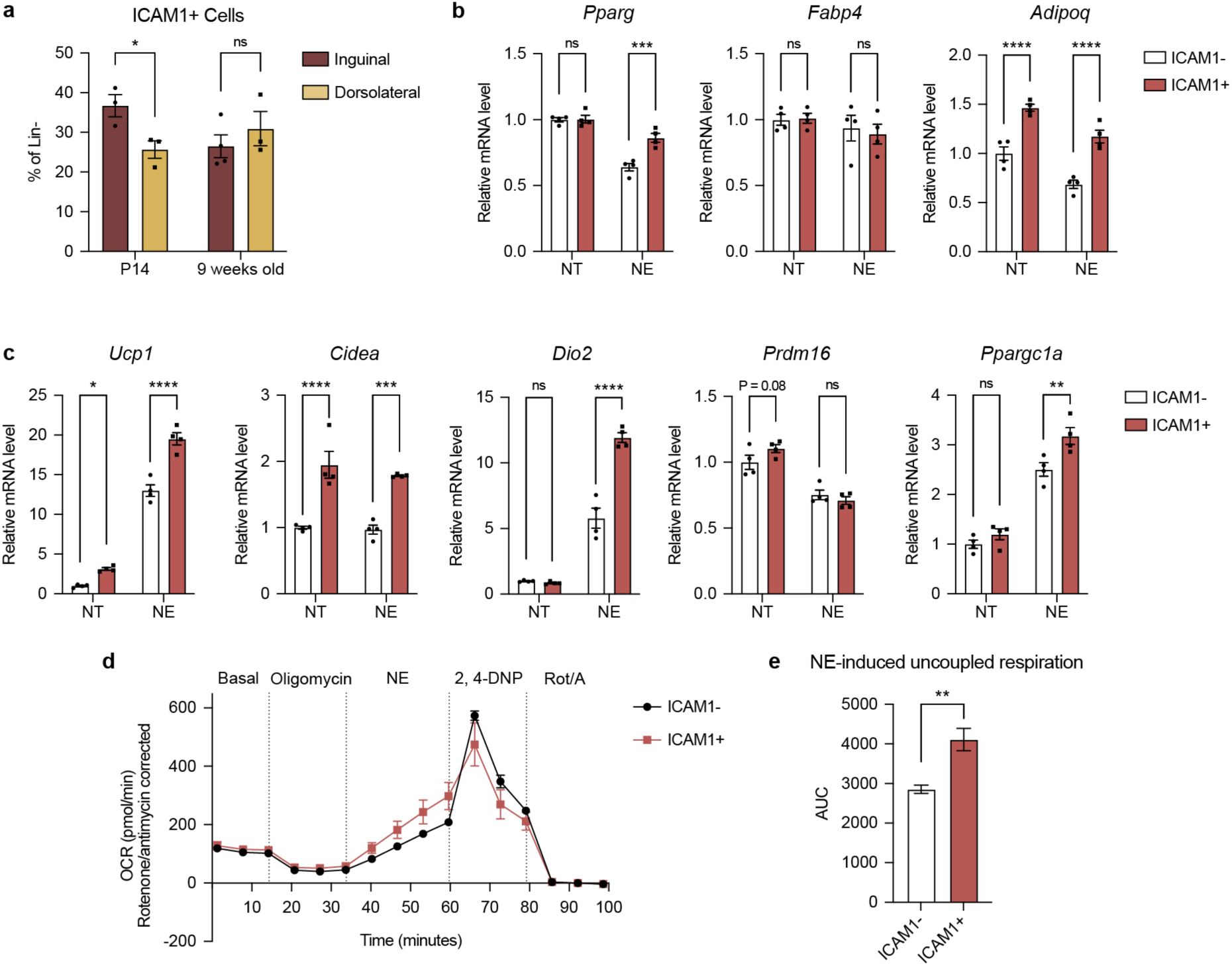
ICAM1+ cells possess high thermogenic potential. **(a)** Percentage of ICAM1+ cells out of all lineage-negative (Lin-) cells in the inguinal and dorsolateral regions in iWAT from P14 and 9-week-old male mice, n = 3-4 mice/group. **(b-c)** qPCR analysis of genes involved in adipogenesis (b) and thermogenesis (c) in adipocytes differentiated from Lin- ICAM1- and Lin- ICAM1+ cells sorted from P14 male mice, n = 4 wells/condition. **(d)** Normalized oxygen-consumption rate (OCR) of adipocytes differentiated from Lin- ICAM1- and Lin- ICAM1+ cells, measured by plate-based respirometry. Adipocytes were treated in order with 3 µM oligomycin, 10 µM norepinephrine (NE), 5 mM 2,4-dinitrophenol (DNP), and 3 µM each of rotenone and antimycin (Rot/A), n = 9-11 wells/condition. Dashed lines indicate starting time for the next treatment. **(e)** Area under curve (AUC) analysis of NE-induced uncoupled respiration shown in (d). In (a-e), data are presented as mean ± SEM. In (a-c), data are analyzed by two-way ANOVA followed by Fisher’s least significant difference (LSD) test. In (e), data are analyzed by Welch’s t-test. *, **, ***, and **** denote P ≤ 0.05, P ≤ 0.01, P ≤ 0.001, and P ≤ 0.0001, respectively. “ns” indicates that no statistical significance was found.

We next examined the potential of ICAM1+ cells to form thermogenic adipocytes *in vitro*. ICAM1+ and ICAM1- cells were isolated from different iWAT regions of P14 mice and differentiated into adipocytes. Both groups formed lipid-laden adipocytes (Extended Data Fig. 7c) and expressed similar levels of several adipogenic markers such as *Pparg* and *Fabp4* (Fig. 4b). However, adipocytes differentiated from ICAM1+ cells exhibited significantly higher mRNA levels of thermogenic genes than those from ICAM1- cells (Fig. 4c). Upon norepinephrine (NE) treatment, which mimics cold-induced sympathetic activity, the ICAM1+ group showed increased thermogenic gene expression and higher uncoupled respiration, as assessed by plate-based respirometry (Fig. 4c-e). Importantly, similar results were obtained using adipocytes derived from IL1R1+ as compared to from IL1R1- cells (Extended Data Fig. 8a-d). Together, these results demonstrate that ICAM1+/IL1R1+ cells from developing iWAT are capable of forming adipocytes with greater thermogenic capacity, supporting their role as precursors of postnatal beige adipocytes.

### Thyroid hormone is essential for postnatal beige adipocyte development

Although cultured ICAM1+/IL1R1+ committed preadipocytes differentiate into adipocytes with greater thermogenic capacity, our iWAT single-cell profiling data (Fig. 3e) and those from others suggest that these cells may be bipotential, capable of giving rise to both beige and white adipocytes^26^. In fact, our pseudotime trajectory analysis predicts that all mature adipocyte subtypes, both beige and white, stem from the ICAM1+/IL1R1+ population as a common precursor. These findings suggest that additional extrinsic cues, likely coinciding with the early developmental period, must be necessary to determine the fate of ICAM1+/IL1R1+ cells.

To search for potential regulators, we extracted genes highly enriched in committed preadipocytes from our snRNA-seq dataset and found that MCT8 (*Slc16a2*), a thyroid hormone triiodothyronine (T3) transporter, was highly expressed, suggesting a role for thyroid hormone in regulating preadipocyte function (Fig. 5a). Notably, both triiodothyronine and thyroxine (T4) exhibit a similar release pattern during early development, with serum levels rising around P10, peaking around P15, and decreasing thereafter—a period that coincides with the peak of postnatal beige adipocyte development^28,29^. *Slc16a2* mRNA expression in the inguinal region of iWAT follows the same developmental pattern. In contrast, the dorsolateral region consistently expressed lower levels of *Slc16a2* throughout development (Extended Data Fig. 9a). Based on these similar temporal and spatial patterns, we next investigated whether thyroid hormone signaling influences ICAM1+/IL1R1+ cell fate determination and postnatal beige adipocyte formation.

**Figure 5.**
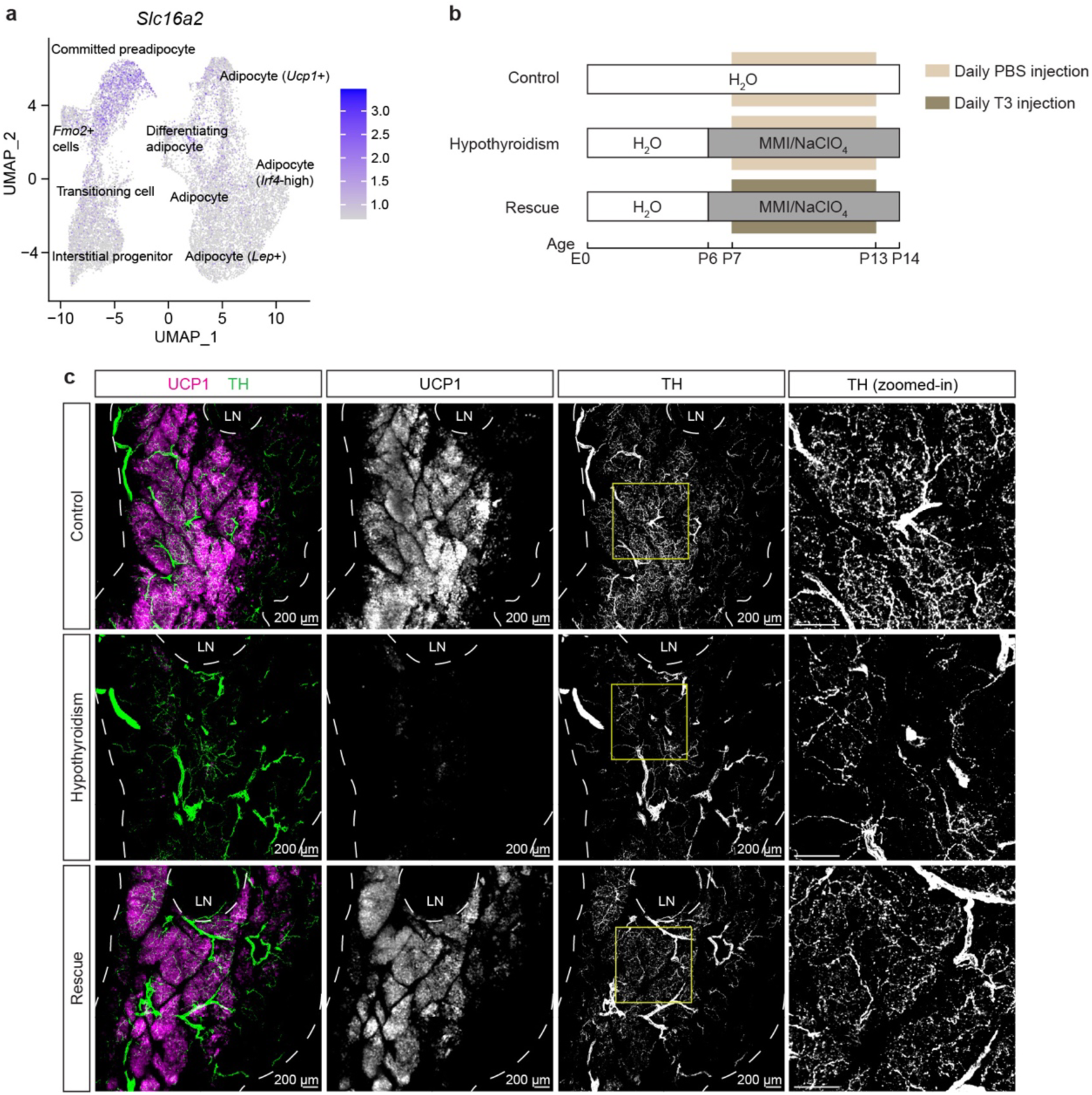
The emergence of postnatal beige adipocytes is dependent on a postnatal surge of thyroid hormones. **(a)** Feature plot showing SCT-normalized expression of *Slc16a2*, a transporter of thyroid hormone T3, detected in the adipocyte and ASPC subset identified through snRNA-seq. **(b)** Nursing female C57BL/6J mice and their progeny were provided with either regular drinking water (H_2_O) or 0.5% sodium perchlorate and 0.05% methimazole dissolved in drinking water (MMI/NaClO_4_) from P6 through P14 to pharmacologically induce hypothyroidism. A group of hypothyroid mice received daily intraperitoneal injections of T3 (3 µg T3/100 g body weight) from P7 to P13 (MMI/NaClO_4_-T3, rescue group), while other hypothyroid and control mice, received daily PBS injection (MMI/NaClO_4_-PBS and H_2_O-PBS). **(c)** Representative MIPs of 100 µm z-stacks of the inguinal region of iWAT from P14 control, hypothyroid, and rescue mice, immunolabeled with UCP1 and tyrosine hydroxylase (TH), a marker for sympathetic fibers. Yellow squares indicate the regions shown in the zoomed-in view (rightmost panels). White dashed lines indicate tissue boundaries. LN, lymph node. Scale bars for all images are indicated.

We isolated committed preadipocytes as described above, differentiated them *in vitro* with or without the addition of T3 throughout the differentiation time course, and evaluated their thermogenic gene expression. We found that T3-treated cells showed a 4.9-fold increase in *Ucp1* expression compared to control cells, a level of induction comparable to that mediated by norepinephrine (6.2-fold; Extended Data Fig. 9b and Fig. 4c). This suggests that T3 directly drives ICAM1+/IL1R1+ cells to differentiate into adipocytes with enhanced thermogenic capacity *in vitro*.

To determine whether thyroid hormone is required for postnatal beige adipocyte development *in vivo*, we induced hypothyroidism in postnatal mice by treating both the pups and their nursing mothers with 0.5% sodium perchlorate (NaClO_4_) and 0.05% methimazole (MMI) in drinking water from P6 through P14^30,31^. In addition to the H_2_O-treated control group, we also included a rescue group, where 3 µg of T3 per 100 g of body weight was co-administered daily with hypothyroidism-inducing drinking water to replace thyroid hormone (Fig. 5b and Extended Data Fig. 9c).

We then analyzed the gene expression profile of iWAT from control (H_2_O-treated), hypothyroid, and rescue mice at P14. We did not observe obvious changes in adipogenic marker expression across all three groups (Extended Data Fig. 9d). Expression of thermogenic markers, such as *Ucp1*, was significantly lower in the hypothyroid group compared to control mice. This reduction was largely restored in the rescue group (Extended Data Fig. 9e). Using whole tissue imaging, we observed that while gross tissue morphology was maintained across groups (Extended Data Fig. 9f), UCP1 immunoreactivity was significantly reduced in iWAT of hypothyroid mice compared to controls and was restored with replacement during this key time window (Fig. 5c). Additionally, hypothyroidism resulted in dramatically reduced sympathetic innervation in the inguinal region of iWAT, which was partially restored in the rescue group (Fig. 5c). Dense sympathetic innervation normally develops in iWAT following PRDM16-dependent postnatal beige adipocyte emergence^10^. Notably, the reduced thermogenic gene expression and sympathetic innervation associated with postnatal hypothyroidism closely resemble the phenotypes observed in adipocyte-specific *Prdm16* knockout mice, where beige adipocyte identity and function are lost due to the absence of this master transcriptional coregulator^10^. These results further indicate that postnatal thyroid hormone signaling is essential for proper postnatal beige adipocyte development and function.

## Discussion

Given its crucial role in regulating whole-body energy homeostasis^19,32^, thermogenic fat has become a major focus of research aimed at enhancing its amount or activity as a potential treatment for obesity and diabetes^33^. A deeper understanding of the developmental origins and cell fate of thermogenic fat could provide a framework for targeting the most relevant cell types and states therapeutically. Unlike classical brown fat cells, which are derived from defined myogenic precursor cells (*Myf5*+) during embryogenesis^34^, the cellular origin of beige adipocytes has remained unresolved. Compelling evidence supports two models for beige adipocyte origin: 1) transdifferentiation of mature white adipocytes and 2) *de novo* adipogenesis from distinct precursors. For example, electron microscopy has identified beige adipocytes containing both brown and white adipocyte-associated mitochondria, suggesting a transition state during transdifferentiation3. Additionally, while *Pdgfra*+ adipocyte precursors in iBAT proliferate and contribute to brown adipogenesis upon cold exposure, no similar recruitment of *Pdgfra*+ cells into beige adipocytes was observed in iWAT^4^, supporting the transdifferentiation model. In contrast, lineage tracing studies have shown beige adipocytes arising from adipogenesis of smooth muscle lineage stromal cells^5,6,8,35^, supporting the *de novo* adipogenesis model. Together, these findings raise the question of how beige adipocytes can be both an alternative state of white adipocytes and a distinct cell type derived from a separate precursor source.

Using temporally defined lineage tracing models and whole-tissue imaging, we present multiple lines of evidence to demonstrate that postnatal beige adipocytes are retained in adult iWAT and are the source of the majority of cold-induced beige adipocytes. Based on these findings, we propose a new model that reconciles these two views of beige adipocyte origin (Fig. 1d). Postnatal beige adipocytes arise from adipogenesis of beige precursors in distinct regions of iWAT from P10 to P28, independent of sympathetic input or environmental temperature^10,11^. These UCP1+ cells transition into a dormant (UCP1-) state in adulthood, morphologically resembling white adipocytes while retaining chromatin features of prior thermogenic gene activity. Upon cold exposure, dormant beige adipocytes reactivate their thermogenic program, accounting for at least 76% of cold-induced beige adipocytes. While short-term cold exposure predominantly reactivates existing postnatal beige adipocytes, chronic cold exposure increases the contribution of *de novo* adipogenesis^36^.

Our model may help reconcile previous findings on transdifferentiation. The morphological resemblance of dormant postnatal beige adipocytes to white adipocytes may have led to their reactivation being interpreted as white-to-beige transdifferentiation in studies lacking lineage tracing markers from early development. Additionally, *de novo* adipogenesis accounts for a small proportion of cold-induced beige adipocytes, with the extent varying depending on the duration of cold exposure^36^.

Our model describes a dormant state in which postnatal beige adipocytes silence their thermogenic program, become morphologically white, yet remain poised for reactivation. Interestingly, previous studies have reported similar beige-to-white and white-to-beige interconversion during rewarming and subsequent cold exposure in adult mice^16,37,38^. In adults, the beige-to-white transition upon cold stimulus withdrawal relies on autophagy-mediated mitochondrial clearance and transcriptional regulation involving glucocorticoid receptor and *Zfp423*^16,38^. In contrast, postnatal beige adipocyte inactivation is temperature-independent, raising questions about what triggers their dormancy and whether similar transcriptional and cellular mechanisms regulate this process.

The emergence of beige adipocytes in early postnatal life and their subsequent whitening during maturation have been observed in other mouse adipose depots and mammalian species. For example, mouse peri-renal fat harbors thermogenic adipocytes that later adopt a white-like phenotype but retain Ucp1-lineage markers^39^. Similarly, large ruminants, including goats and reindeer, develop abundant thermogenic fat around internal organs in early life, which undergoes rapid whitening within weeks^40,41^. In these species, postnatal thermogenic fat serves as a key adaptation for thermoregulation, allowing young animals to maintain core temperature even in extreme cold before fur and skeletal muscle fully develop^42^. This suggests that postnatal beige adipocytes represent an evolutionarily conserved mechanism for defending body temperature in young mammals. Notably, transcriptomic and morphological analyses of human peri-renal fat identified dormant thermogenic adipocytes in adults^43^, suggesting that the inactivation of developmentally programmed thermogenic adipocytes may be conserved in humans. Cold stress in adult animals appears to reawaken these dormant thermogenic adipocytes for cold adaptation. Similar recall of developmentally established programs in response to physiological stress has been observed for cardiac metabolism and fetal hemoglobin expression^44,45^. Beyond thermoregulation, beige adipocytes confer additional metabolic benefits, such as improved insulin sensitivity^32^. Investigating which benefits persist in dormant beige adipocytes could reveal a novel cell state as a therapeutic target.

Importantly, we identified that *Pdgfrb*+ cells, which include VSMCs, pericytes, and other mesenchymal cells such as ASPCs in iWAT^23^, significantly contribute to postnatal beige adipocytes. When adipogenesis from these cells is blocked, postnatal beige adipocytes fail to develop, whereas white adipocytes appear to form normally in iWAT. However, the VSMC reporter failed to label any postnatal beige adipocytes, indicating that the *Pdgfrb*+ cell population contributing to postnatal beige adipocytes is distinct from VSMCs. To identify these non-VSMC *Pdgfrb*+ cells, we profiled iWAT cells at single-cell resolution and focused on ASPCs as another cluster expressing *Pdgfrb*. Pseudotime trajectory analysis, combined with published ASPC annotations^26^, identified ICAM1+ and IL1R1+ committed preadipocytes as beige precursors. This population has previously been shown to be highly adipogenic and capable of forming adipocytes when transplanted into developing iWAT^26^. Here, we demonstrate that these cells differentiate into adipocytes with higher thermogenic capacity *in vitro*, supporting a role as beige precursors. Corroborating our finding, a recent study employing an elegant genetic approach to track both *Pdgfrb*+ and *Pdgfra*+ lineages showed that dual-expressing cells (committed preadipocytes), but not *Pdgfrb*+ only cells (VSMCs and pericytes), contribute to *de novo* adipogenesis in adult iWAT during chronic cold exposure^36^. Collectively, these findings suggest that PDGFRB+ PDGFRA+ ICAM1+ IL1R1+ cells are likely key contributors to beige adipocytes during both early tissue morphogenesis and chronic cold challenge. Ever since the description of beige adipocytes as a distinct thermogenic fat cell type in 2012^2^, it has been unclear whether a stable pool of beige precursors can be identified *in vivo*. Our identification of PDGFRB+ PDGFRA+ ICAM1+ IL1R1+ committed preadipocytes as bipotent precursors now offers the potential to isolate these cells for further characterization and therapeutic development. Notably, white adipocyte development in iWAT remained largely intact when adipogenesis was blocked in *Pdgfrb*+ cells, suggesting the presence of a *Pdgfrb*- precursor population responsible for producing the majority of white adipocytes in iWAT, which remains to be identified.

The postnatal surge in thyroid hormone is critical for organismal development, driving the maturation process of various cell types such as cardiomyocytes, cerebellar Purkinje cells, and cortical interneurons^46–48^. Interestingly, the developmental timing of postnatal beige adipocyte emergence aligns closely with this surge in mice^10,29^ and other species such as reindeer^41,49^. Here, we demonstrate that thyroid hormone is a crucial cue required for the development of postnatal beige adipocytes. Systemic hypothyroidism during this period prevents beige adipocyte formation, while co-administration with T3 rescued this defect. Mechanistically, our *in vitro* experiments with ICAM1+/IL1R1+ precursors suggest that thyroid hormone can act directly on these precursors to facilitate beige differentiation. Supporting this, recent studies have shown that thyroid hormone signaling directly regulates adipocyte precursor commitment in both BAT and iWAT in adult mice^50^. It is likely that the postnatal thyroid hormone surge similarly alters ICAM1+/IL1R1+ precursor commitment, potentiating their differentiation into a beige adipogenic lineage. However, further studies, such as targeted manipulation of thyroid hormone receptors and transporters in ICAM1+/IL1R1+ cells, are needed to exclude systemic effects and uncover the underlying molecular mechanisms. Overall, our findings support the crucial role of thyroid hormone in synchronizing growth, organ maturation, and thermoregulation in newborn mammals.

In summary, we propose a new model that reconciles previously divergent findings on the origin of beige adipocytes. Our findings highlight the crucial role of developmentally preformed beige adipocytes in adult beige fat formation. We propose that these cells originate from ICAM1+/IL1R1+ committed preadipocytes in distinct regions of iWAT in a thyroid hormone-dependent manner. Our studies demonstrate that preformed dormant beige adipocytes serve as a major source of adult beige adipocytes, suggesting that pharmacologically targeting this cell state could offer exciting new strategies to enhance thermogenic fat cell activity. Furthermore, investigating the mechanisms underlying the maintenance, proliferation, and differentiation of ICAM1+/IL1R1+ cells across development and aging may reveal novel approaches to increase the abundance of thermogenic fat.

## Acknowledgments

We thank Philipp Scherer for providing the Ucp1-rtTA mouse line; the Rockefeller Bioimaging (RRID:SCR_017791), Flow Cytometry (RRID:SCR_017694), Genomics (RRID:SCR_020986), Fisher Drug Discovery Resource Centers and Comparative Bioscience Center for assistance and support; J. Luo and W. Wang from the Rockefeller University Bioinformatics Core for technical assistance with the snRNA-seq experiment; X. Zhu, M. Kim, and members of the laboratory of P.C. for valuable comments and suggestions. This work was supported by the National Institute of Diabetes and Digestive and Kidney Diseases grant DK120649 to P.C., DK104789, DK119163 to R.K.G., DK056123 to A.H., and DK056123S1 to M.J. R. J.C. was supported by a Helen Hay Whitney Fellowship, M.S. by the American Heart Association (16POST26420136 and 19CDA34670007), N.M.B. and C.K.H. by a Medical Scientist Training Program grant from the National Institute of General Medical Sciences of the National Institutes of Health under award number T32GM152349 to the Weill Cornell/Rockefeller/Sloan Kettering Tri-Institutional MD-PhD Program.

## Author contributions

Z.L., J.C., and P.C. conceived and designed the study. Z.L., J.C., M.S., M.J. R., Q.Z., R.X., Y.L., A.M., J.W., L.Y., L.R.P.C., E.F.-E., N.M.B., Z.H., C.K.H., and W.B. carried out experiments. T.T. wrote ImageJ macros for imaging quantification. M.R.P. and T.S.C. analyzed the ATAC-seq data. Z.L., J.C., M.S., R.K.G., and P.C. analyzed data. A.H. gave expert advice on thyroid hormone experiments. Z.L., J.C., and P.C. wrote the manuscript with input from all authors.

---

**Extended Data Figure 1.**
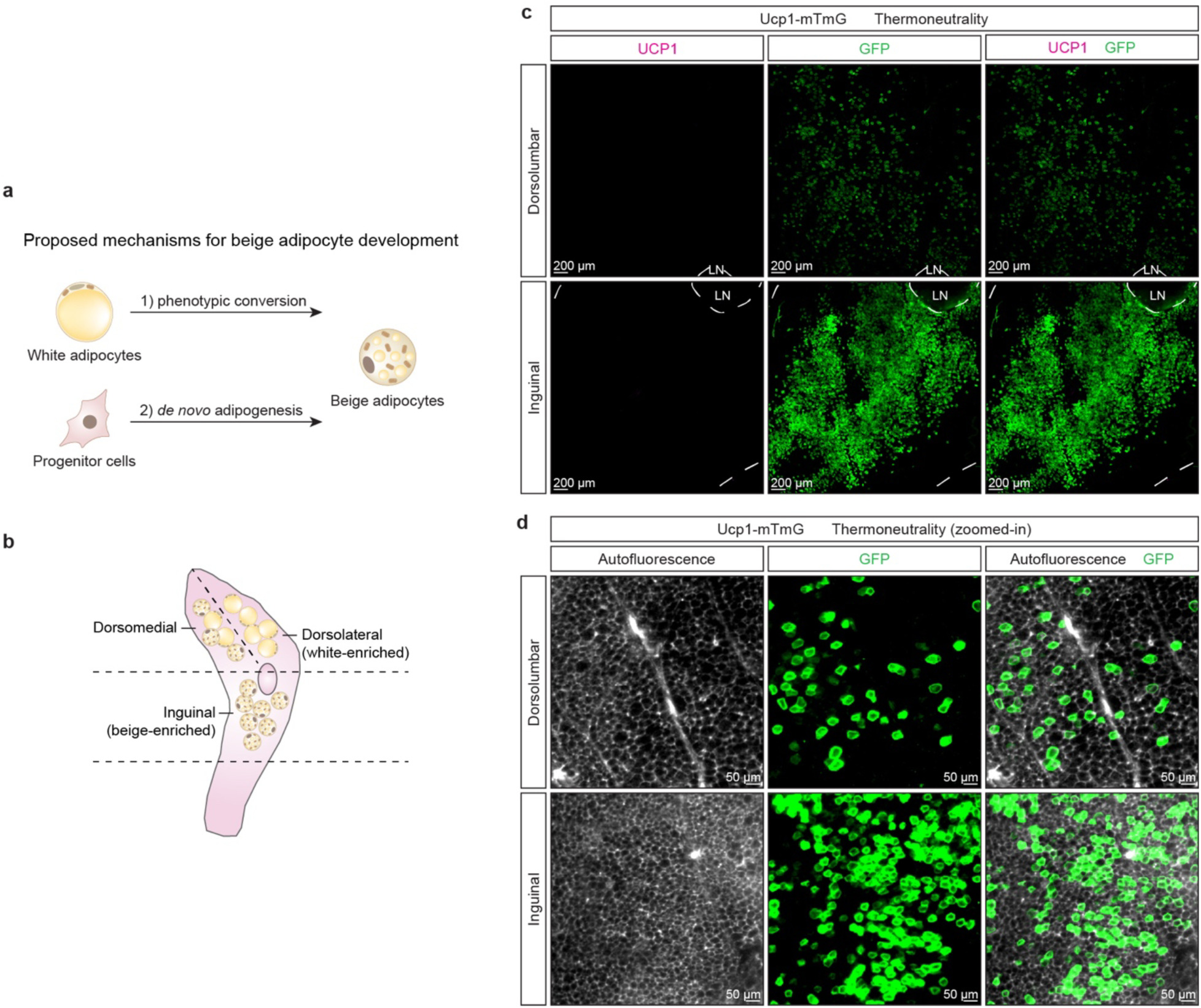
Postnatal beige adipocytes persist in adult mice born and raised at thermoneutrality. **(a)** Proposed mechanisms for beige adipocyte development: 1) phenotypic conversion from white adipocytes or 2) *de novo* adipogenesis from beige progenitor cells. **(b)** Schematic illustration of iWAT regionality. Using lymph node as a landmark, iWAT can be divided into an inguinal region and a dorsolumbar region, which is further subdivided into dorsomedial and dorsolateral regions. Beige adipocytes are enriched in the inguinal region, while white adipocytes are enriched in the dorsolateral region in both postnatal and adult mice. **(c)** Whole-mount immunostaining for UCP1 (magenta) and GFP (green) in the dorsolumbar and inguinal regions of iWAT collected from 10-week-old Ucp1-mTmG (*Ucp1-Cre*; *ROSA^mT/mG^*) born and raised at thermoneutrality. MIPs of 300 µm z-stacks are shown. White dashed lines indicate tissue boundaries. LN, lymph node. **(d)** Zoomed-in optical sections showing autofluorescence signals (white) and GFP immunostaining. Inactive beige adipocytes (GFP+) have similar morphology to white adipocytes (GFP-). Scale bars for all images are indicated.

**Extended Data Figure 2.**
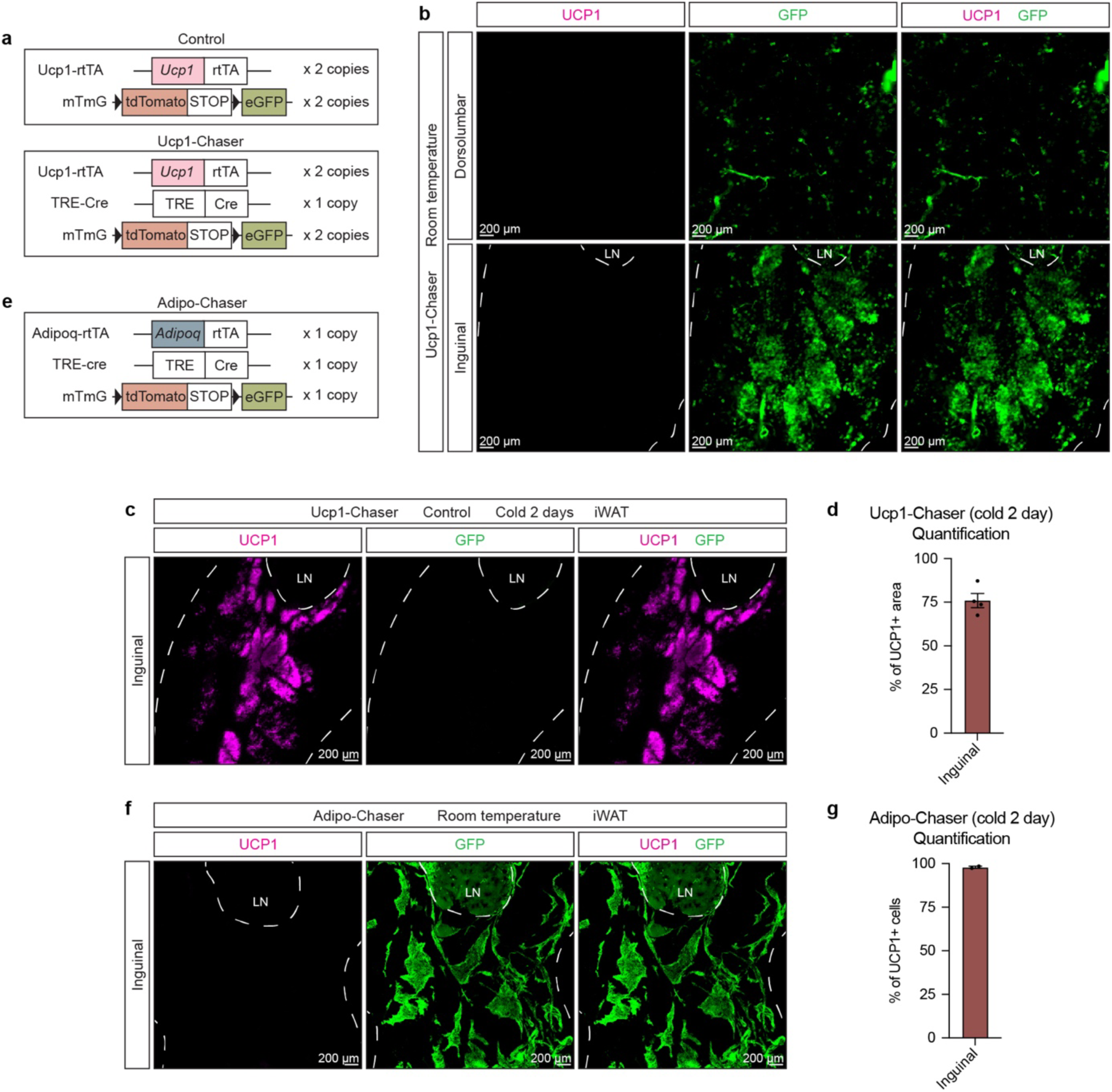
Cold-inducible beige adipocytes are mainly derived from postnatal beige adipocytes. **(a)** Schematic representation of the genetic components of control and Ucp1-Chaser mice. Ucp1-Chaser mice carry two *Ucp1-rtTA* alleles, 1 copy of *TRE-Cre*, and two *ROSA^mT/mG^* alleles. Littermates that lack *TRE-Cre* allele were used as controls. **(b)** Representative MIPs of the dorsolumbar and inguinal regions of iWAT collected from 9-week-old Ucp1-Chaser mice that were treated with doxycycline-containing diet from E14 to P35 and subsequently raised on regular chow diet at room temperature. Samples were immunolabeled with UCP1 (magenta) and GFP (green). MIPs of 30 µm z-stacks are shown. **(c)** Immunostaining for UCP1 and GFP in the inguinal region of iWAT collected from a Ucp1-Chaser control mouse (Cre-) that was fed with doxycycline diet postnatally and exposed to cold in adulthood for 2 days. MIPs of 30 µm z-stacks are shown. **(d)** Quantification of UCP1+ GFP+ area out of total UCP1+ area in the inguinal region in Ucp1-Chaser mice that were exposed to cold for 2 days, n = 4 mice. **(e)** Genetic components of Adipo-Chaser mice. Adipo-Chaser mice carry 1 copy each of *Adipoq-rtTA*, *TRE-Cre*, and *ROSA^mT/mG^* alleles. **(f)** Immunostaining for UCP1 and GFP in sectioned inguinal region of iWAT from Adipo-Chaser mice that were treated with doxycycline diet postnatally and raised on a regular chow diet afterwards at room temperature. MIPs of 25 µm z-stacks are shown. **(g)** Quantification of UCP1+ GFP+ cells out of total UCP1+ cells in the inguinal region for Adipo-Chaser mice that were exposed to cold for 2 days, n = 2 mice. In (b-c) and (f), white dashed lines indicate tissue boundaries. LN, lymph node. Scale bars for all images are indicated. Quantification in (d) and (g) is presented as mean ± SEM.

**Extended Data Figure 3.**
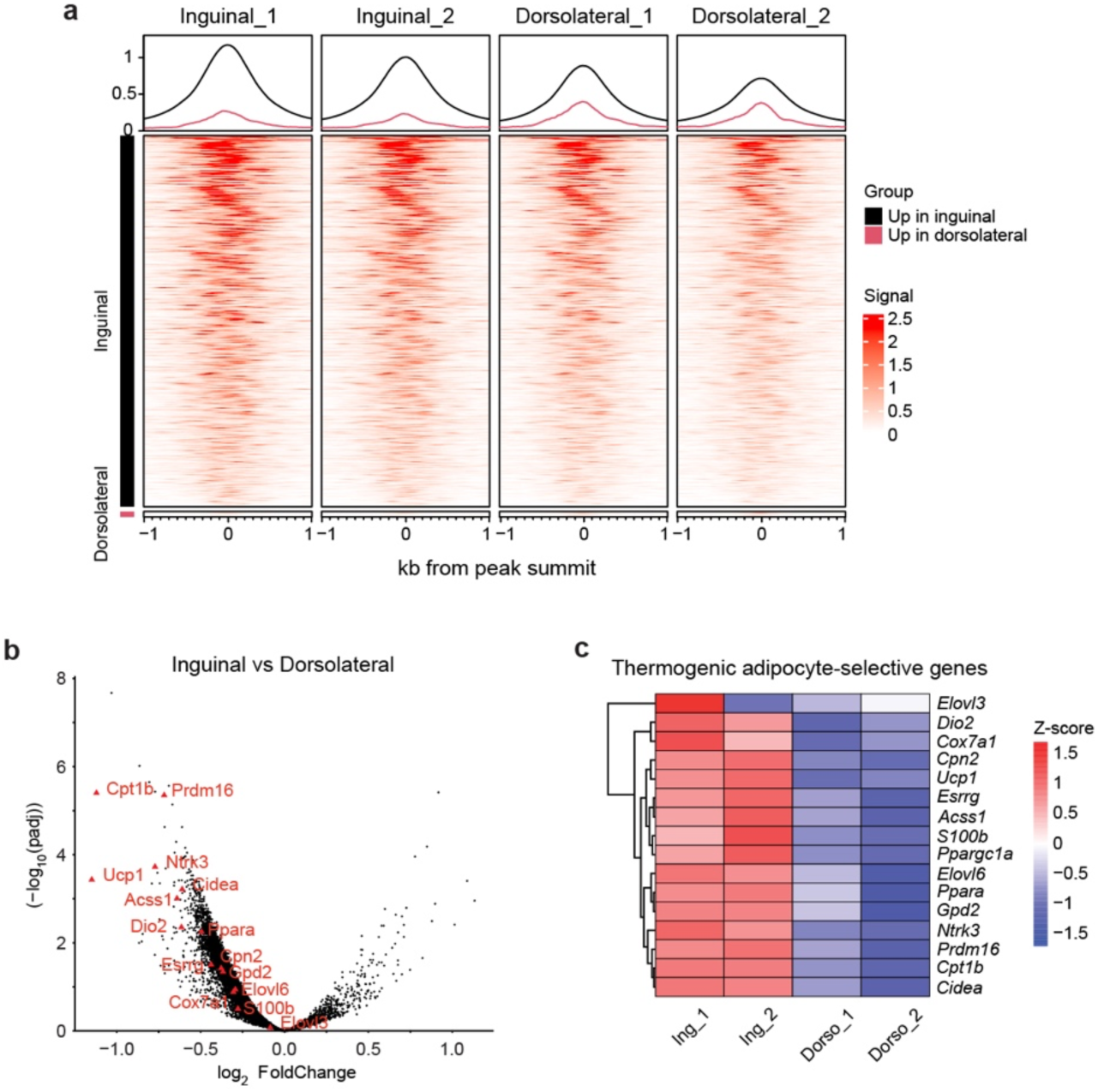
Dormant beige adipocytes retain chromatin features of prior thermogenic activity. **(a)** Genomic heatmaps depicting ATAC-seq signal peaks overlapping the transcriptional start sites (TSS) that have significantly different chromatin accessibility (Wald Test, adjusted p-value < 0.05) between the inguinal and dorsolateral regions of iWAT. ATAC-seq was performed on adipocytes isolated from inguinal and dorsolateral regions of iWAT from 5-week-old Adipo-NuTRAP mice (*Adipoq-Cre*; *ROSA^NuTRAP^*), n = 2. **(b)** Volcano plot demonstrating differences in accessibility at peaks that overlap TSS between the inguinal and dorsolateral regions. Dots and text marked in red highlight genes previously shown to be enriched in thermogenic adipocytes. **(c)** Heatmap of chromatin accessibility of peaks that overlap TSS for thermogenic genes in the inguinal (ing) and dorsolateral (dorso) regions. Values represent a Z-score of the log2 counts for each gene, across samples.

**Extended Data Figure 4.**
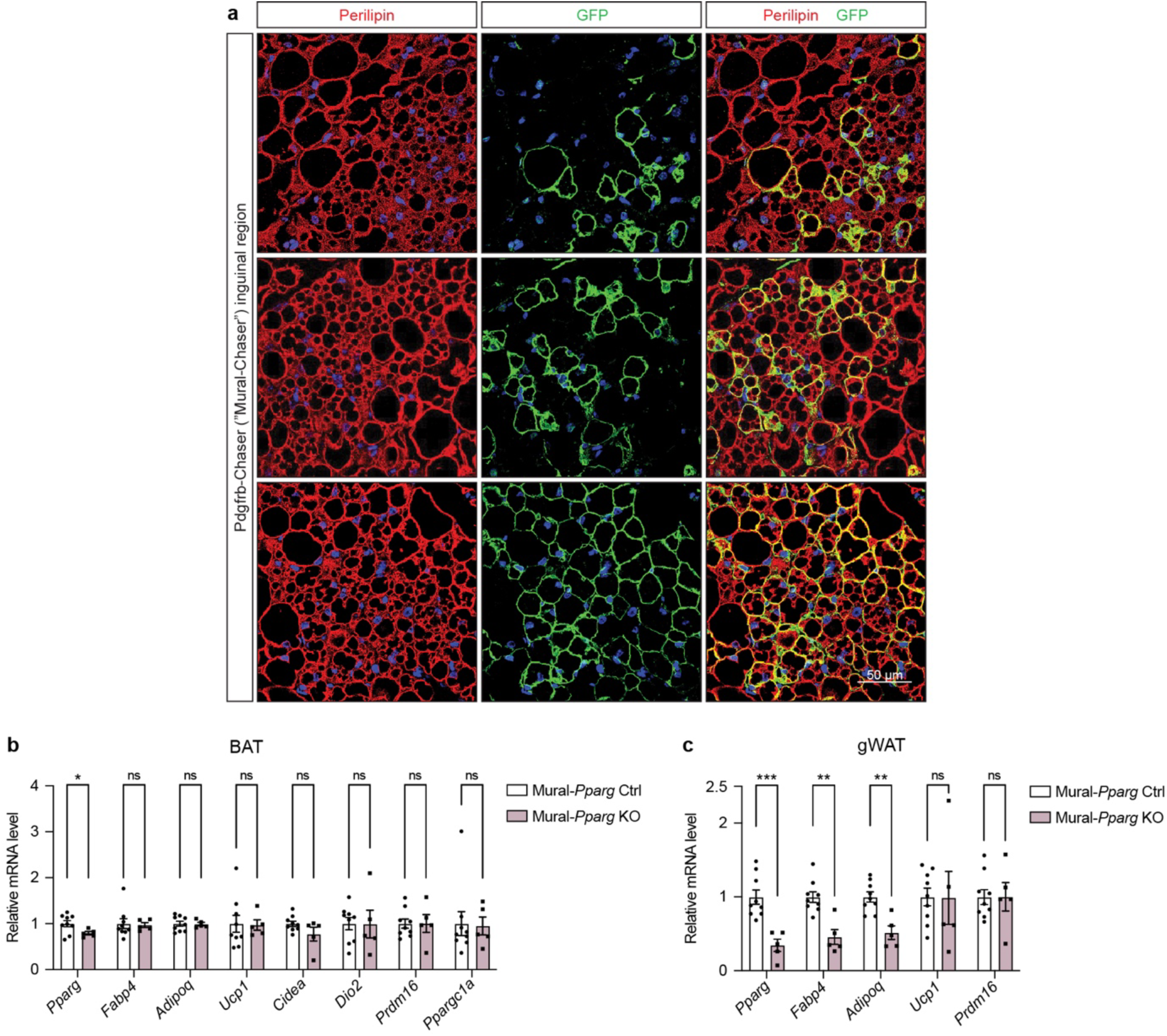
*Pdgfrb*+ cells give rise to multilocular postnatal beige adipocytes. **(a)** High-magnification images of the inguinal region of iWAT collected from P21 Mural-Chaser mice that were fed with doxycycline diet from E13. Samples were immunolabeled with perilipin (red) and GFP (green). Three biological replicates are shown from the top to the bottom. Scale bar is indicated. **(b-c)** Relative mRNA level of genes involved in adipogenesis and thermogenesis in brown fat (BAT) (b) and peri-gonadal fat (gWAT) (c) from control and Mural-*Pparg* KO mice, n = 5-9 mice/group. Data are presented as mean ± SEM and analyzed by Welch’s t-test. *, **, and *** denote P ≤ 0.05, P ≤ 0.01, and P ≤ 0.001, respectively. “ns” indicates that no statistical significance was found.

**Extended Data Figure 5.**
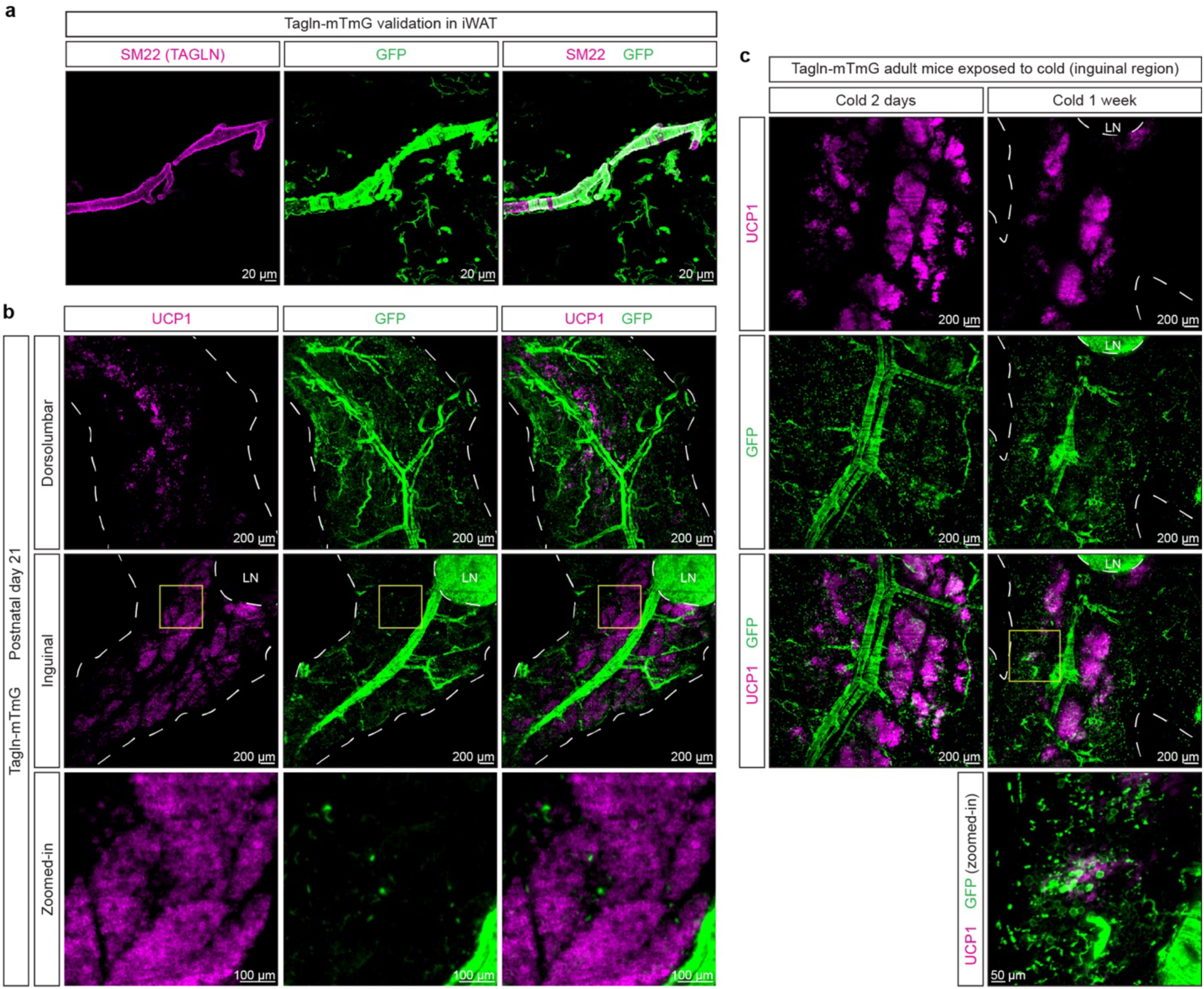
VSMCs are not the major source of beige adipocytes. **(a)** Immunostaining of SM22 (TAGLN; magenta) and GFP (green) in sectioned iWAT from P21 Tagln-mTmG mice born and raised at room temperature. MIPs of 10.6 µm z-stacks are shown. **(b)** Representative whole-mount images of the dorsolumbar and inguinal regions of iWAT from P21 Tagln-mTmG mice kept at room temperature, immunolabeled with UCP1 (magenta) and GFP (green). MIPs of 50 µm z-stacks are shown. Yellow squares indicate the regions shown in the zoomed-in view. **(c)** Whole-mount immunostaining of UCP1 and GFP in adult Tagln-mTmG mice exposed to 2 days or 1 week of cold. MIPs of 50 µm z-stacks are shown. Yellow squares indicate the regions shown in the zoomed-in view, showing the sparse VSMC-derived beige adipocytes that only emerge after 1 week of cold exposure. In (b-c), white dashed lines indicate tissue boundaries. LN, lymph node.

**Extended Data Figure 6.**
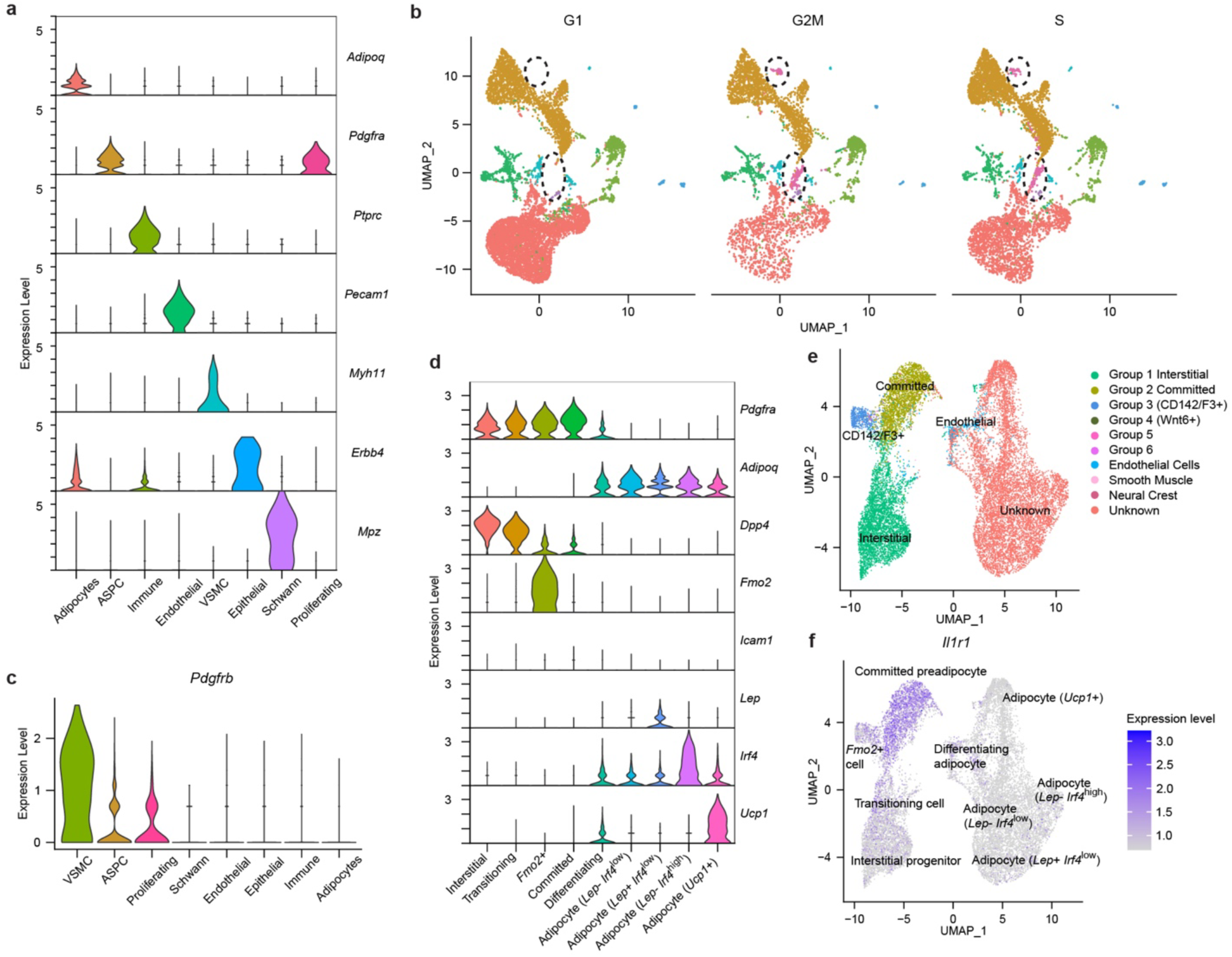
snRNA-seq of the inguinal and dorsolumbar regions of iWAT from P14 mice. **(a)** Violin plot showing SCT-normalized expression of marker genes for identified cell types. **(b)** UMAP-embedding of cell cycle predictions of high-quality cells identified in snRNA-seq. Clusters outlined with dashed lines highlight proliferating cells, which are exclusively predicted to be in the G2 or S phase. **(c)** Violin plot showing SCT-normalized expression of *Pdgfrb* for identified cell types. **(d)** Violin plot displaying SCT-normalized expression of marker genes for adipocyte and adipocyte progenitor and stem cell (ASPC) subtypes. **(e)** UMAP-embedding of adipocyte and ASPC subcluster annotations, generated using a single-cell reference mapping method with a published dataset in Merrick et al. as the reference^26^. **(f)** UMAP-embedding showing SCT-normalized expression of *Il1r1*, our newly proposed marker for committed preadipocytes.

**Extended Data Figure 7.**
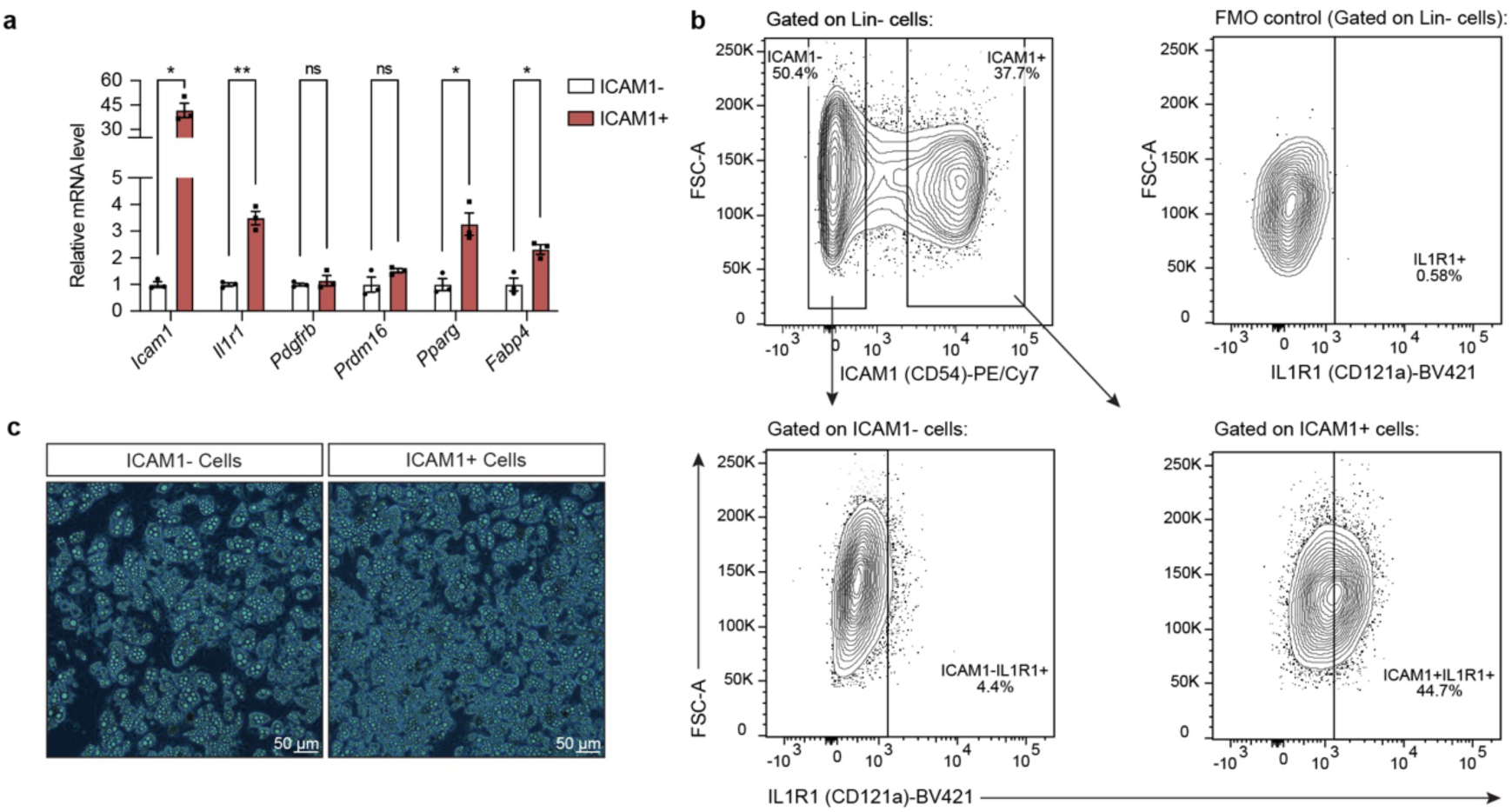
ICAM1 and IL1R1 mark a similar group of Lin- cells in iWAT. **(a)** Relative mRNA level of *Icam1, Il1r1, Pdgfrb, Prdm16, Pparg,* and *Fabp4* in Lin- ICAM1- and Lin- ICAM1+ cells, isolated from the stromal vascular fraction (SVF) of iWAT in P19 mice, by fluorescence-activated cell sorting, n = 3 mice. Data are presented as mean ± SEM and analyzed by Welch’s t-test. * and ** denote P ≤ 0.05 and P ≤ 0.01, respectively. “ns” indicates that no statistical significance was found. **(b)** Flow cytometry results showing IL1R1 immunostaining on Lin- ICAM1- cells (lower left panel) and Lin- ICAM1+ cells (lower right panel) in iWAT SVF of P14 mice. The upper left panel displays the gating strategy used to identify ICAM1- and ICAM1+ cells, while the upper right panel shows the fluorescence minus one (FMO) control used to determine gating for IL1R1 positivity. **(c)** Brightfield microscope images of differentiated Lin- ICAM1- and Lin- ICAM1+ cells sorted from P14 male mice.

**Extended Data Figure 8.**
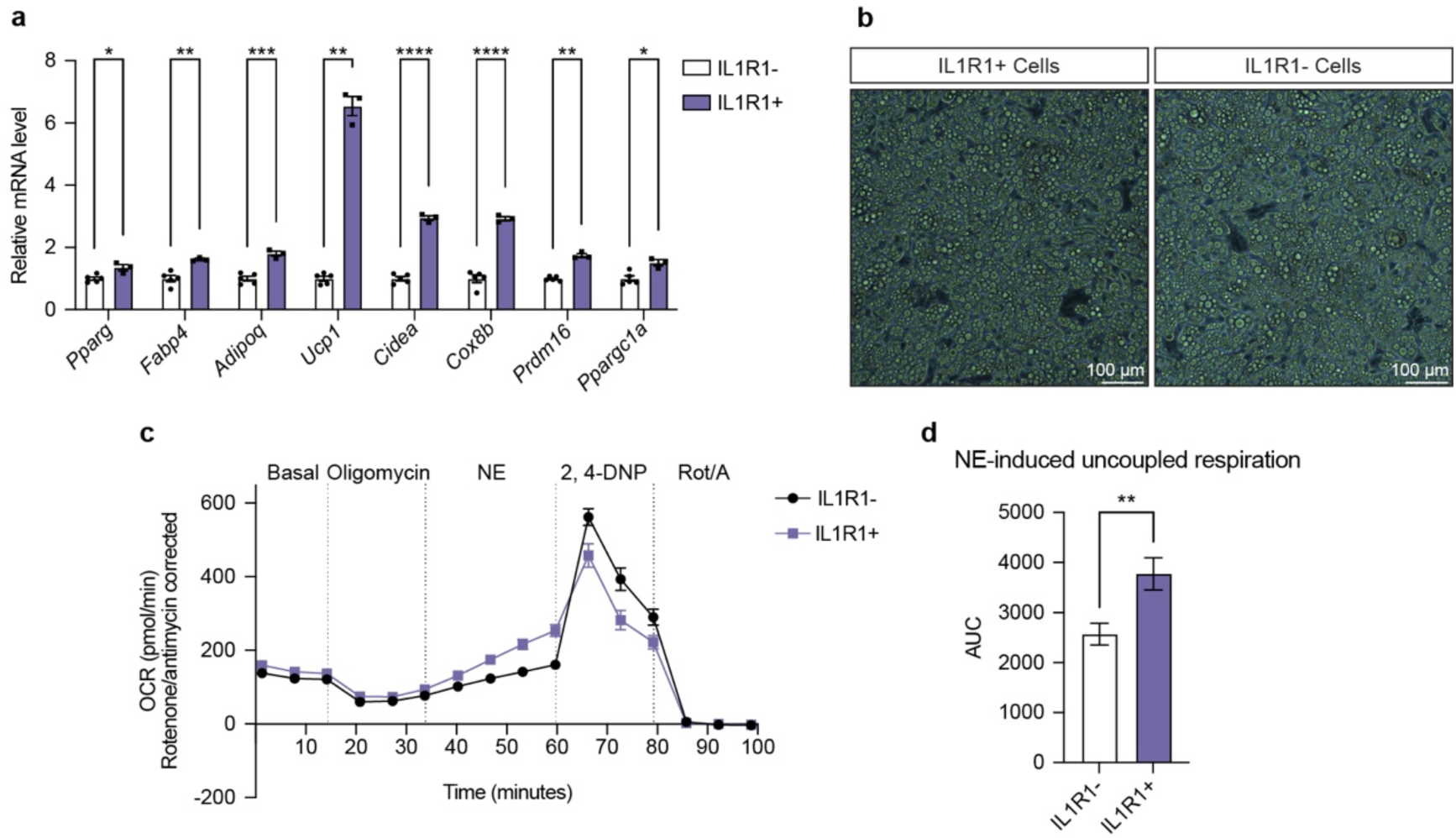
IL1R1+ cells exhibit high thermogenic potential. **(a)** qPCR analysis of genes involved in adipogenesis and thermogenesis in adipocytes differentiated from Lin- IL1R1- and Lin- IL1R1+ cells sorted from P14 to P18 male mice, n = 3-5 wells/condition. **(b)** Brightfield microscope images of differentiated Lin- IL1R1- and Lin- IL1R1+ cells sorted from P14 male mice. **(c)** Normalized oxygen-consumption rate (OCR) of adipocytes differentiated from Lin- IL1R1- and Lin- IL1R1+ cells, measured by plate-based respirometry. Adipocytes were treated in order with 3 µM oligomycin, 10 µM norepinephrine (NE), 5 mM 2,4-dinitrophenol (DNP), and 3 µM each of rotenone and antimycin (Rot/A), n = 12 wells. Dashed lines indicate starting time for the next treatment. **(d)** Area under curve (AUC) analysis of NE-induced uncoupled respiration shown in (c). In (a-d), data are presented as mean ± SEM. Data in (a) and (d) are analyzed by Welch’s t-test. In (a) and (d), *, **, ***, and **** denote P ≤ 0.05, P ≤ 0.01, P ≤ 0.001, and P ≤ 0.0001, respectively.

**Extended Data Figure 9.**
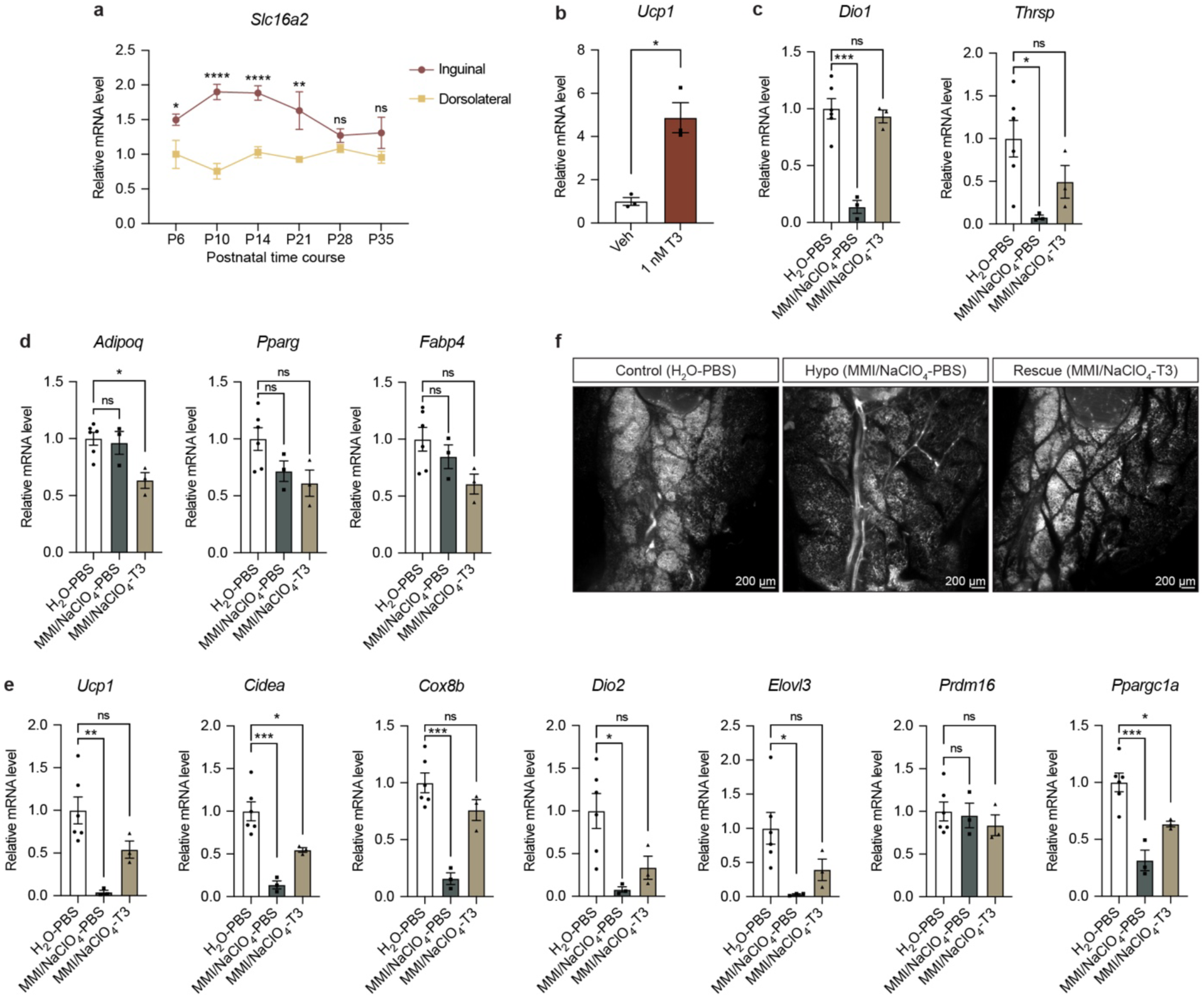
Thyroid hormone is a key regulator of postnatal beige adipocyte development. **(a)** Gene expression level of *Slc16a2* in the inguinal and dorsolateral regions of iWAT from P6, P10, P14, P21, P28, and P35 male mice, n = 3-5 mice/group. **(b)** Relative mRNA level of *Ucp1* in differentiated committed preadipocytes treated with vehicle (Veh) control or 1 nM T3, throughout the differentiation time course, n = 3 wells/group. **(c)** qPCR analysis of *Dio1* and *Thrsp* in liver, which sensitively respond to thyroid hormone changes, n = 3-6 mice/group. **(d-e)** Relative mRNA level of genes involved in adipogenesis (d) and thermogenesis (e) in the inguinal region of iWAT from P14 control (H_2_O-PBS), hypothyroid (MMI/NaClO_4_-PBS), and rescue (MMI/NaClO_4_-T3) mice. **(f)** Autofluorescence signals detected in optical sections of the inguinal region of iWAT from control, hypothyroid, and rescue mice. Gross tissue morphology was maintained across the groups. In (a-e), data are presented as mean ± SEM. In (a), data are analyzed by two-way ANOVA followed by Fisher’s LSD test. In (b), data are analyzed by Welch’s t-test. In (c), data are analyzed by one-way ANOVA followed by Bonferroni’s multiple comparison test. In (a-e), *, **, ***, and **** denote P ≤ 0.05, P ≤ 0.01, P ≤ 0.001, and P ≤ 0.0001, respectively. “ns” indicates that no statistical significance was found.

## Methods

### Animals

Ucp1-mTmG mice were generated by crossing *Ucp1-Cre* (JAX 024670) and *ROSA^mT/mG^* (JAX 007676) mice. Ucp1-Chaser mice were generated by crossing *Ucp1-rtTA* (provided by Dr. P. Scherer, UTSW)^1^, *TRE-Cre* (JAX 006234), and *ROSA^mT/mG^* mice. Adipo-Chaser mice were generated by crossing *Adipoq-rtTA* (JAX 033448), *TRE-Cre*, and *ROSA^mT/mG^* mice. Adipo-NuTRAP mice were generated by crossing *Adipoq-Cre* (JAX 028020) and *ROSA^NuTRAP^* (JAX 029899) mice. Mural-Chaser mice were generated by crossing *Pdgfrb-rtTA* (JAX 028570), *TRE-Cre,* and *ROSA^mT/mG^* mice as previously described^2^. Mural-*Pparg* KO mice were generated by crossing *Pdgfrb-rtTA, TRE-Cre,* and *Pparg^fl/fl^* (JAX 004584) mice. *Tagln*-mTmG mice were generated by crossing *Tagln-Cre* (JAX 017491) and *ROSA^mT/mG^* mice. Wild-type mice of various ages were generated by crossing male and female C57BL/6J mice purchased from Jackson Laboratory (JAX 000664). *Adipoq-rtTA* was generated on a C57BL/6N background. All other animals were maintained on a C57BL/6J background.

All animal experiments were performed according to protocols approved by the Institutional Animal Care and Use Committee at the Rockefeller University, the University of Texas Southwestern Medical Center, or Duke University. All animals were maintained on a 12-hour dark/light cycle with free access to food and water.

#### Doxycycline treatment

To achieve postnatal labeling of progenitor cells and mature adipocytes, pregnant females were fed a chow diet containing 600 mg/kg doxycycline (Bio-Serv, S4107) from 13 to 15.5 days after vaginal plug detection until the indicated time. This doxycycline start time was selected because iWAT tissue morphogenesis initiates between embryonic days 14 and 16^3^. Mice were otherwise maintained on a standard chow diet (Research Diets 5053). Mice were housed at 23 °C unless specified. For cold exposure experiments, mice were housed at 8 °C with one or two mice per cage for the indicated duration.

#### Hypothyroidism induction and rescue

To induce hypothyroidism, nursing females and their pups received 0.5% sodium perchlorate (Sigma-Aldrich 410241) and 0.05% methimazole (Sigma-Aldrich M8506) in their drinking water from P6 to P14. Control mice were provided regular drinking water. To restore euthyroidism, postnatal mice received daily intraperitoneal injections of 3,3’,5-Triiodo-L-thyronine sodium salt (T3; Sigma-Aldrich T6397) dissolved in sterile phosphate-buffered saline (PBS) at 3 µg T3/100 g body weight.

### Adipo-Clear

#### Delipidation

Adipo-Clear was performed following a previously published protocol^4,5^. Specifically, intracardiac perfusion was performed with PBS, followed by 10% formalin (Fisher Scientific SF100). Fat pads were dissected and post-fixed in 10% formalin at 4°C overnight and washed with PBS for 1 hour three times. Samples were then dehydrated in a gradient of 20%, 40%, 60%, and 80% methanol/B1N buffer (0.3 M glycine, 0.1% Triton X-100, 0.01% NaN_3_, in H_2_O, pH 7.4) and 100% methanol for 30 minutes each. After dehydration, samples were delipidated with 100% dichloromethane (Sigma-Aldrich 270997) three times. Delipidated samples were then washed with 100% methanol for 30 minutes twice. Samples were then bleached with 5% H_2_O_2_ in methanol for 1 hour and rehydrated in a reverse methanol gradient of 80%, 60%, 40%, and 20% in B1N buffer and 100% B1N buffer for 30 minutes each. Samples were then incubated in B1N buffer overnight and blocked with PtxwH buffer (0.1% Triton X-100, 0.05% Tween 20, 2 µg/mL Heparin, 0.02% NaN_3_, in PBS) for at least 2 hours. After blocking, samples were either directly stained with antibodies for whole-tissue imaging analysis or used for cryo-sectioning.

#### Whole-mount immunostaining

Samples were incubated with primary antibodies diluted in PtxwH buffer for 4 days and then washed with PtxwH buffer for 5 minutes, 10 minutes, 15 minutes, 20 minutes, 1 hour, 2 hours, 4 hours, and overnight. Samples were then incubated with secondary antibodies for 4 days and washed with PtxwH buffer using the same time sequence as the primary antibody washes. After secondary antibody washes, samples were washed with PBS for 30 minutes three times and then embedded in 0.8% agarose/PBS. Embedded samples were incubated in a gradient of 25%, 50%, and 75% methanol/H_2_O for 30 minutes each. Samples were then incubated in 100% methanol for 30 minutes twice and 2 hours once. After methanol incubation, samples were incubated in 100% dichloromethane for 1 hour three times and then 100% dibenzyl ether (Sigma-Aldrich 108014) for 2 hours twice. Samples were stored at room temperature in dark before imaging.

#### Cryo-sectioning

Samples were incubated in 25% sucrose/PBS solution for 2 hours and then frozen in Tissue-Tek O.C.T compound (Sakura Finetek USA, 4583). Frozen tissues were then sectioned into 50 µm sections using a Leica CM3050 S cryostat. Sections were rehydrated in 0.05% Triton X-100 in PBS for 30 minutes and then blocked with 3% donkey serum in PtxwH buffer for 1 hour. After blocking, samples were incubated in primary antibodies diluted in PtxwH for 4 hours and then washed with PtxwH buffer for 5 minutes, 10 minutes, and 30 minutes.

Secondary antibodies diluted in PtxwH were next added to samples. After 4 hours of incubation, samples were washed again with PtxwH buffer for 5 minutes, 10 minutes, 30 minutes, and 1 hour. Samples were then stained with 0.5 µg/mL DAPI (Thermo Scientific D1306) for 20 minutes. After washing with PBS for 5 minutes, 10 minutes, and 10 minutes, samples were mounted in antifade mountant (Prolong Gold, Thermofisher Scientific P10144) and sealed with a coverslip.

### Paraffin-embedded sections and immunofluorescence

Dissected tissues were fixed in 4% paraformaldehyde overnight. Paraffin embedding, sectioning, and hematoxylin and eosin staining, were performed at the Molecular Pathology Core Facility at UTSW. Dewaxed and rehydrated slides were placed in chambers containing 1× R-Buffer A pH 6.0 solution and antigen retrieval was performed using Antigen Retriever 2100 (Electron Microscopy Sciences) for 2 hours. Following one PBS wash for 5 minutes, Fx Signal Enhancer (Invitrogen) was added to the slides for 30 minutes at room temperature. Slides were then blocked for 30 minutes in PBS containing 10% normal goat serum at room temperature. Primary antibodies were diluted in PBS containing 10% normal goat serum and added to paraffin sections overnight at 4 °C. Following overnight incubation, slides were washed in PBS and incubated with secondary antibodies diluted in PBS containing 10% normal goat serum for 2 hours at room temperature. Washed slides were mounted with Prolong Anti-Fade mounting medium containing DAPI (Invitrogen) before images were acquired for analysis.

### Antibodies

Primary antibodies used in this study include anti-UCP1 (1:4000, Abcam ab209483), anti-GFP (1:500, Aves labs GFP-1020), anti-Perilipin (1:1500, Fitzgerald 20R-PP004), anti-SM22 (1:200, Novus NBP1-33003), and anti-TH (1:200, Millipore AB1542) antibodies. Secondary antibodies used in this study include Alexa-568 conjugated anti-rabbit (1:200, Thermo Scientific A10042), Alexa-647 conjugated anti-chicken (1:200, Jackson ImmunoResearch 703-605-155), and Alexa-647 conjugated anti-sheep (1:200, Thermo Scientific A-21448) antibodies.

### Microscopy

#### Light sheet microscopy

Whole-mount samples were imaged on a light sheet microscope (UltraMicroscope II, LaVision Biotec) with 1.3X and 4X objective lenses and an sCMOS camera (Andor Neo) at the Rockefeller University Bioimaging Resource Center. Images were acquired with the Imspector Pro software 5.1.328 (LaVision BioTec). Samples were immersed in dibenzyl ether when imaging and one-sided laser light sheet was used. 488, 561, and 640 nm laser channels were acquired. Samples were scanned at a step-size of 2.5 µm.

#### Confocal microscopy

Tissue sections were imaged on an inverted LSM 780 laser scanning confocal microscope (Zeiss) equipped with 10X, 20X, and 63X objective lenses at the Rockefeller University Bioimaging Resource Center. 405, 488, 561, and 633 nm laser channels were acquired. Samples were scanned at a step-size of 4.19 µm for the 10X objective, 1.17 µm for the 20X objective, and 1 µm for the 63X objective.

#### Cell imaging

Cell images were acquired with an inverted brightfield microscope (Zeiss) equipped with a 20X objective lens, using the Zeiss Labscope Microscope software.

#### Imaging of paraffin-embedded sections

Brightfield and fluorescent images were acquired using a Keyence BZ-X710 microscope. Confocal images were captured using Zeiss LSM880 Airyscan system at the Live Cell Imaging Core at UTSW.

#### Image Processing

All whole-mount and confocal images and videos were generated using Imaris software (10.2.0). Maximum intensity projections were generated using the “Ortho Slicer” function. Optical sections were obtained using the “Slice” function. All images were captured using the “Snapshot” tool. All videos were made with the “Animation” tool. Cell images were directly exported from the Zeiss Labscope Microscope software. The scale bar was calculated in Fiji^6^.

#### Imaging quantification

All imaging quantifications were performed in Fiji^6^. For Adipo-Chaser, 7 to 10 regions were randomly selected for each sample and imaged with a 63X objective on an inverted LSM 780 laser scanning microscope. For each image, one z-slice is extracted from every five z-slices in the entire z-stack. UCP1+ cells and UCP1+GFP+ cells were manually counted by the “Cell Counter” tool in Fiji. At least 200 UCP1+ cells were counted for each sample. Two independent researchers each counted half of the total cells in each sample. The final counts of UCP1+ and UCP1+GFP+ cells were compiled and used to calculate the labeling percentage. For Ucp1-Chaser, thresholds were manually set for each channel in each sample.

One z-slice was extracted from every ten z-slices in the full z-stack. UCP1+ and UCP1+GFP+ pixel counts were quantified per sample, and the percentage of UCP1+GFP+ area relative to total UCP1+ area was calculated as UCP1+GFP+ pixel count divided by UCP1+ pixel count.

### ATAC-seq

#### Nuclei isolation and sorting

Inguinal adipose tissues from *Adipoq-Cre*; *ROSA^NuTRAP^* mice were microdissected into inguinal and dorsolateral portions as previously described^7^, snap-frozen in liquid nitrogen, and stored at −80 °C. Nuclei isolation was adapted from a published protocol^8^.

Frozen tissues from two mice were pooled per sample, cut into small pieces, and homogenized using a Dounce homogenizer in nuclei extraction buffer (10 mM Tris-HCl, 5 mM CaCl_2_, 3 mM Mg(OAc)₂, 0.17 mM BME, 320 mM sucrose, 0.1 mM EDTA, 0.1% NP-40, protease inhibitor). The homogenate was incubated on ice for 10 min, filtered through a 100 µm cell strainer, and centrifuged at 200 r.c.f. for 10 min at 4 °C. The supernatant containing lipid and cytoplasmic fractions was discarded, and the nuclei pellet was resuspended in 400 µL of nuclei resuspension buffer (10 mM Tris-HCl, 10 mM NaCl, 3 mM MgCl_2_, 0.1% tween 20, 320 mM sucrose). The nuclei suspension was then mixed with an equal volume of 50% iodixanol solution (50% iodixanol, 10 mM Tris-HCl, 10 mM NaCl, 3 mM MgCl_2_, 0.1% tween 20) to reach a final concentration of 25% iodixanol. A 29% iodixanol solution (29% iodixanol, 10 mM Tris-HCl, 10 mM NaCl, 3 mM MgCl_2_, 0.1% tween 20, 160 mM sucrose) was carefully layered underneath, followed by a 35% iodixanol layer (35% iodixanol, 10 mM Tris-HCl, 10 mM NaCl, 3 mM MgCl_2_, 0.1% tween 20, 160 mM sucrose). The gradient was centrifuged at 10,000 r.c.f. for 20 min at 4 °C with the brake off. The nuclei band was collected in 200 µL at the 29%-35% iodixanol interface, fully resuspended, and diluted with 400 µL of nuclei resuspension buffer before centrifugation at 500 r.c.f. for 10 min at 4 °C. The purified nuclei pellet was recovered in 200 µL of nuclei resuspension buffer. Resuspended nuclei were sorted using a BD FACS Aria II, gating single adipocyte nuclei based on FSC, SSC, DyeCycle Ruby, GFP, and RFP fluorescence. A total of 50,000 nuclei were collected per sample.

#### Transposition and library preparation

50,000 sorted adipocyte nuclei were centrifuged at 500 r.c.f. for 10 min at 4 °C. The nuclei pellet was gently resuspended in 50 ul of transposition reaction mix (25 ul 2X TD buffer, 2.5 ul transposase, 16.5 ul PBS, 0.5 ul 1% digitonin, 0.5 ul 10% tween 20, 5 ul H_2_O) and incubated at 37 °C for 30 min in a thermomixer at 1000 RPM. The transposition reaction was purified using the Qiagen MinElute Reaction Cleanup Kit according to the manufacturer’s instructions. Transposed DNA was amplified and barcoded following a published protocol^9^ and purified using a double-sided bead purification method with AMPure XP beads. Briefly, amplified DNA was incubated in 0.5X volume of AMPure XP beads for 10 min at room temperature, then placed on a magnetic rack for 5 min. An additional 1.3X PCR reaction volume of AMPure XP beads was added and incubated for 10 min at room temperature, followed by another 5 min on the magnetic rack. The supernatant was discarded, and beads were washed with 200 µL 80% ethanol. After air-drying, DNA was eluted from the beads in 20 µL nuclease-free H2O and quantified using TapeStation. Libraries were pooled and sequenced using a NovaSeq system using a 2 × 50 bp paired end sequencing format.

#### ATAC-seq data analysis

Sequencing reads were aligned against the mouse mm10 genome using the BSgenome.Mmusculus.UCSC.mm10 Bioconductor package (version 1.4.0), with Rsubread’s alignment method in paired-end mode, with fragments of 1–5000 base pairs in length considered correctly paired (version 1.30.6)^10^. Normalized, fragment signal bigWigs were created with the rtracklayer package (version 1.40.6). Peak calls were made with MACS2 software in BAMPE mode^11^.

Differential ATAC-seq signals were identified using the DESeq2 package by making pairwise comparisons between groups of interest^12^. Significance of differentially accessible genes was set at padj <0.05, with Benjamini-Hochberg used to correct for multiple testing. Peaks were assigned to genes using ChIPseeker (version 1.36.0), and the annotation TxDb.Mmusculus.UCSC.mm10.knownGene (version 3.4.0). The Transcription Start Site meta plots were produced using the profileplyr. Heatmaps of accessibility at specific genes were generated with Pheatmap R package (version 1.0.12), with Z-score scaling of logged counts for each TSS associated peak across conditions. All analyses were performed using R (version 4.3.3). Additional plots were made with ggplot2 (version 3.5.1). The list of thermogenic adipocyte-selective genes^13^ includes *Otop1*, *Cpt1b*, *Cidea*, *Ucp1*, *Cox7a1*, *Cox8b*, *Ntrk3*, *Cpn2*, *Dio2*, *Elovl6*, *S100b*, *Gpd2*, *Ppargc1a*, *Esrrg*, *Eva1*, *Elovl3*, *Acaa2*, *Ppara*, *Acss1*, and *Prdm16*.

### Single nucleus-RNA sequencing and analysis

#### Nuclei isolation

Inguinal and dorsolumbar regions of inguinal adipose tissue were microdissected as previously described^7^ from twenty-one P14 C57BL/6J mice, snap-frozen in liquid nitrogen, and stored at −80 °C. The nuclei isolation protocol was adapted from a published paper^14^. A total of 20-22 frozen fat pads from each region were transferred into 2 mL of TST buffer (146 mM NaCl, 21 mM MgCl_2_, 10 mM Tris-HCl pH 7.5, 1 mM CaCl_2_, 0.01% Molecular Grade BSA, 0.2 U/µL RNase inhibitor, 0.03% Tween-20, in Ultrapure H_2_O) in a gentleMACS C tube (Miltenyi Biotec 130-093-237). Tissues were homogenized immediately using a gentleMACS Tissue Dissociator (Miltenyi Biotec) by running the “mr_adipose_01” program twice. After homogenization, samples were incubated on ice for 10 min and filtered through a 70 µm MACS SmartStrainer (Miltenyi Biotec 130-098-462) into a new 15 mL falcon tube. The gentleMACS C tube was then rinsed with 3 mL of ST buffer (146 mM NaCl, 21 mM MgCl_2_, 10 mM Tris-HCl pH 7.5, 1 mM CaCl_2_, 0.2 U/µL RNase inhibitor (Sigma-Aldrich 3335402001), in Ultrapure H_2_O) and the wash buffer was filtered through the same 70 µm MACS SmartStrainer and combined with the homogenate. Samples were centrifuged at 500 r.c.f. for 5 min at 4 °C, and the supernatant was removed. The pellet was resuspended in 1.5 mL of resuspension buffer (0.1% Molecular Grade BSA, 0.2 U/µL RNase inhibitor, in PBS) without disturbing the pellet and centrifuged again under the same conditions. The pellet was further purified with an iodixanol gradient as described in the ATAC-seq nuclei isolation section. After centrifugation, the nuclei band was collected in 50 µL at the 29%-35% iodixanol interface, diluted with 200 µL resuspension buffer, fully resuspended, and centrifuged at 500 r.c.f. for 5 min at 4 °C. The purified nuclei pellet was recovered in 30 µL of resuspension buffer. Nuclei from the same region were combined as one sample.

#### Library preparation and sequencing

For each sample 16,000 nuclei were loaded in one channel of a Chromium Chip (10X Genomics). Chromium Next GEM Single Cell 3′ Kit v3.1, 16 rxns PN-1000268 (10X Genomics) was used for all samples. cDNA libraries were generated following the manufacturer’s protocol (10X Genomics). 17 cycles were used for the cDNA amplification step. cDNA libraries were quantified using TapeStation and sequenced using a NovaSeq S2 system in a 2 × 50 bp paired end sequencing format, twice, at the Rockefeller University Genomics Resource Center. Raw data from both sequencing runs were combined for analysis.

#### Data analysis

Raw sequencing data were demultiplexed from FASTQ files and aligned against mouse mm10 genome using Cell Ranger (10X Genomics, v6.1.2). Unfiltered feature-barcode matrices were obtained from the Cell Ranger outputs and analyzed with CellBender^15^ (version 0.2.0), at a learning rate of 1e-5, to remove empty droplets and ambient RNA contamination.

Each sample was then evaluated by Scrublet^16^ for doublet determination and all cells called as doublets were removed from downstream analysis. Unique molecular identifiers (UMIs), gene numbers, mitochondrial gene ratios, novelty score (gene numbers/UMI), and cell cycle score were determined for each sample by Seurat^17^ (version 5.0.1). Only droplets with > 1000 UMIs, > 1000 genes, a novelty score > 0.8, and a mitochondrial ratio < 0.1 were included for downstream analysis.

Filtered samples were then normalized using SCTransform and regressed on mitochondrial gene ratios. Normalized samples were integrated using canonical correlation analysis (CCA) from Seurat. Clusters were calculated using 24 principal components and a resolution of 0.4. Clusters were identified as adipocytes, ASPC, immune cells, endothelial cells, VSMC, epithelial cells, Schwann cells, and proliferating cells by examining marker gene expression and cell cycle scores. Clusters identified as adipocytes and ASPC were subsetted, re-normalized, re-integrated, and re-clustered as described above. 16 principal components and a resolution of 0.6 were used for clustering. Identified clusters include interstitial progenitors, transitioning cells, *Fmo2+* cells, committed preadipocytes, differentiating adipocytes, *Lep- Irf4^low^* adipocytes, *Lep+ Irf4^low^* adipocytes, *Lep- Irf4^high^* adipocytes, and *Ucp1+* adipocytes. Adipocyte subtypes were identified by examining marker gene expression. ASPC subtypes were annotated using the “Transfer data” function from Seurat, with the scRNA-seq data from subcutaneous fat in P12 WT mice published in Merrick et al. as the reference dataset^18^. Marker genes for each cluster were calculated using a Wilcoxon Rank Sum test. Genes were considered as markers only if their log_2_ fold change in average expression within the cluster was > 0.25 relative to all other clusters combined and if they were detected in at least 25% of cells in either the test cluster or all other clusters. Pseudotime trajectory analysis was performed using Slingshot^19^ (version 2.8.0). “Interstitial Progenitors” were specified as the starting cluster. All analyses were performed using R (version 4.3.2).

### Flow cytometry and fluorescence-activated cell sorting

Inguinal and dorsolumbar regions of inguinal adipose tissue were microdissected. For postnatal animals, fat pads were directly digested with digestion buffer (10 mg/mL Collagenase D (Roche 11088882001), 2.4 mg/mL Dispase II (Roche 04942078001), 10 mM CaCl_2_, in Hank’s Balanced Salt Solution without calcium, magnesium, and phenol red) for 30 minutes at 37 °C in a shaking water bath, after dissection. For adult animals, fat pads were first minced into roughly 2 mm ´ 2 mm ´ 2 mm tissue chunks using spring scissors and then digested under the same conditions as described above. Digested tissues were then mixed 1:1 with DMEM/F-12 GlutaMAX media containing 10% FBS and 1% P/S. Mixed homogenate was filtered through a 100 µm MACS SmartStrainer (Miltenyi Biotec 130-110-917) and centrifuged at 500 r.c.f. for 10 min at 4 °C. The supernatant was discarded, and the cell pellet was resuspended in ACK lysis buffer (Thermo Scientific A1049201) to lyse red blood cells. After 5 min of incubation at room temperature, the sample was diluted 1:10 with PBS and centrifuged at 500 r.c.f. for 10 min at 4 °C. The supernatant was discarded. If fixable viability dye was used, the cell pellet was directly resuspended in fixable viability dye and incubated for 15 minutes at room temperature in dark. Samples were otherwise directly incubated in Fc block (1:100, BD 553142) diluted in FACS buffer (25 mM HEPES pH 7.0, 0.5% BSA, 2 mM EDTA, in DPBS) on ice in dark. After 15 min of incubation, fluorophore-conjugated antibodies diluted in FACS buffer were directly added to each sample to reach a final dilution as listed below. Cells were incubated in antibodies for 30 minutes on ice in the dark and then diluted 1:1 with FACS buffer. Cells were centrifuged at 500 r.c.f. for 5 min at 4 °C and resuspended in DAPI buffer (56 ng/mL, in FACS buffer) or FACS buffer, if fixable viability dye was used. Stained cells were then analyzed by a BD LSR-Fortessa cell analyzer or sorted by a BD FACSAria II cell sorter, configured with 355, 405, 488, 561, and 640 nm lasers, at the Rockefeller University Flow Cytometry Resource Center. For direct RNA extraction, cells were sorted into TRIzol (Invitrogen) and stored at −80 °C. For culturing, cells were sorted into DMEM/F-12 GlutaMAX media containing 10% FBS and 1% Penicillin/Streptomycin (P/S).

Flow antibodies used in this study include APC/Cyanine7-conjugated anti-CD45 (1:800, clone 30-F11, BioLegend 103116), APC/Cyanine7-conjugated anti-CD31 (1:100, clone 390, BioLegend 102440), APC/Cyanine7-conjugated anti-TER119 (1:100, clone TER-119, BioLegend 116223), PE/Cyanine7-conjugated anti-CD54 (ICAM1) (1:200, clone YN1/1.7.4, BioLegend 116122), and BV421-conjugated anti-CD121a (IL1R1) (1:100, clone 35F5, BD 564387). Zombie Green Fixable Dye (1:1000, BioLegend 423112) was used as fixable viability dye. Flow cytometry analysis was performed in FlowJo 10.9.0. Lineage negative cells were defined as CD45-, CD31-, and TER119-.

### Cell culture

Sorted cells were grown in DMEM/F-12 GlutaMAX media containing 10% FBS and 1% P/S on a 12-well Corning BioCoat Collagen I plate. Once cells reached confluency, they were differentiated in DMEM/F-12 GlutaMAX media containing an adipogenic cocktail for 6 to 8 days. The cocktail contained 0.5 mM IBMX, 1 µM dexamethasone, 1 µM rosiglitazone, and 850 nM insulin for the first 2 days, followed by 1 µM rosiglitazone and 850 nM insulin for the next 2 days, and 850 nM insulin alone for an additional 2 to 4 days. For norepinephrine (NE) treatment, cells were treated between day 6 and 7 of differentiation with DMEM/F-12 GlutaMAX media containing 10 µM NE and 850 nM insulin for 6 hours. For T3 treatment, 1 nM T3 (Sigma-Aldrich T2877) was added throughout the entire differentiation process. Cells were maintained at 37 °C with 10% CO_2_.

### Plate-based respirometry

Sorted cells were first seeded in DMEM/F-12 GlutaMAX media containing 10% FBS and 1% P/S on non-collagen coated tissue culture-treated plates. After 1 or 2 days of culturing, seeded cells were trypsinized and plated onto an Agilent Seahorse XFe96/XF Pro Cell Culture Microplate (Agilent 103793-100) coated with Collagen I, at a density of 1’10^4^ cells per well. Cells were differentiated the next day after seeding using the same differentiation method as described above. A mitochondrial stress assay was performed between day 7 and 8 of differentiation. On the day of the experiment, cells were first washed with pre-warmed Seahorse XF DMEM media containing 10 mM Seahorse XF Glucose, 1 mM Seahorse XF Pyruvate, and 2 mM Seahorse XF L-Glutamine (Agilent 103680-100) and incubated with the same media at 37 °C in a non-CO2 incubator for 1 hour. Right before the assay, the culturing media was switched to a BSA-containing media (2% fatty acid-free BSA (Sigma-Aldrich A6003), 10 mM Seahorse XF Glucose, 1 mM Seahorse XF Pyruvate, and 2 mM Seahorse XF L-Glutamine, in Seahorse XF DMEM media). Oxygen consumption rate (OCR) was measured by a calibrated XFe96/XF Pro sensor cartridge with a XFe96 Extracellular Flux Analyzer (Agilent) at the Rockefeller University Drug Discovery Resource Center. Cells were treated in order with 3 µM oligomycin, 10 µM norepinephrine (NE), 5 mM 2,4-dinitrophenol (DNP), and 3 µM each of rotenone and antimycin (Rot/A) throughout the measurement. Data were normalized to the average non-mitochondrial respiration measured after the final Rot/A treatment.

### Gene expression analysis

Total RNA was extracted from cultured cells using RLT buffer (Qiagen) with 10 µL/mL beta-mercaptoethanol or from sorted cells and tissues using TRIzol (Invitrogen) along with RNeasy micro kits (Qiagen). For qPCR analysis, RNA was reverse transcribed using the high-capacity cDNA reverse transcription kit (Applied Biosystems). cDNA was used in qPCR reactions containing SYBR-green fluorescent dye (Applied Biosystems). Relative mRNA expression was determined by normalization with *Tbp* (TATA-box binding protein) or *Rps18* (ribosomal protein S18) levels using the ΔΔCt method. The sequences of primers used in this study are listed in Supplementary Table 1 and Supplementary Table 2.

### Statistical analysis

All statistical analyses were performed using GraphPad Prism 10 (GraphPad Software, San Diego, CA, USA). For all quantifications, we estimated the approximate effect size based on independent preliminary studies. The sample size for each experiment is indicated in the figure legends or method sections. Measurements were taken from distinct samples, except for the continuous measurements taken in the plate-based respirometry experiments. Binary comparisons were performed with unpaired two-sided Welch’s *t*-test. Statistical analyses of data involving 2 variables were performed with two-way ANOVA, followed by a Fisher’s least significant difference (LSD) test, for preplanned comparisons, unless otherwise indicated. Statistical analyses of data involving 3 conditions for a single variable were performed with one-way ANOVA, followed by Bonferroni’s multiple comparisons test. The statistical details for each experiment are specified in figure legends. P-values below 0.05 were considered as significant throughout the study.

## Data availability

The ATAC-seq data shown in Extended Data Fig. 3 have been deposited in Gene Expression Omnibus (GEO) under the accession number GSE289918. The snRNA-seq data shown in Fig. 3 have been deposited in GEO under the accession number GSE289919. Both datasets are currently private and will be released upon publication. Other data supporting the findings of this study are available from the corresponding author upon reasonable request.

## Code availability

Custom code for the P14 snRNA-seq analyses and for the ATAC-seq analyses has been deposited in Zenodo. The record is currently under embargo and will be made public upon publication.

---

**Supplementary Table 1.**
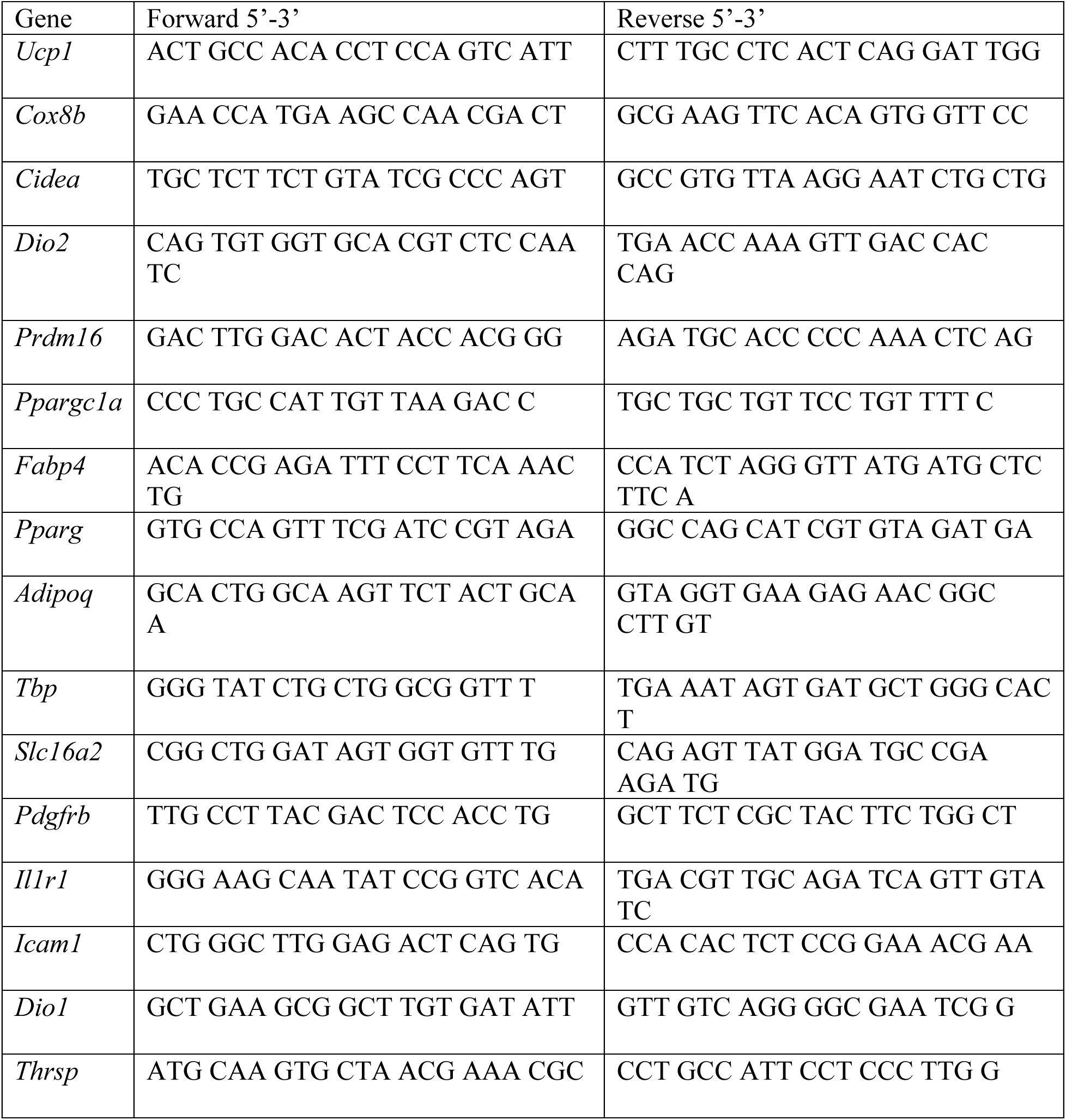
qPCR primer sequences used in Figure 4, Extended Data Figure 7, 8, 9.

**Supplementary Table 2.**
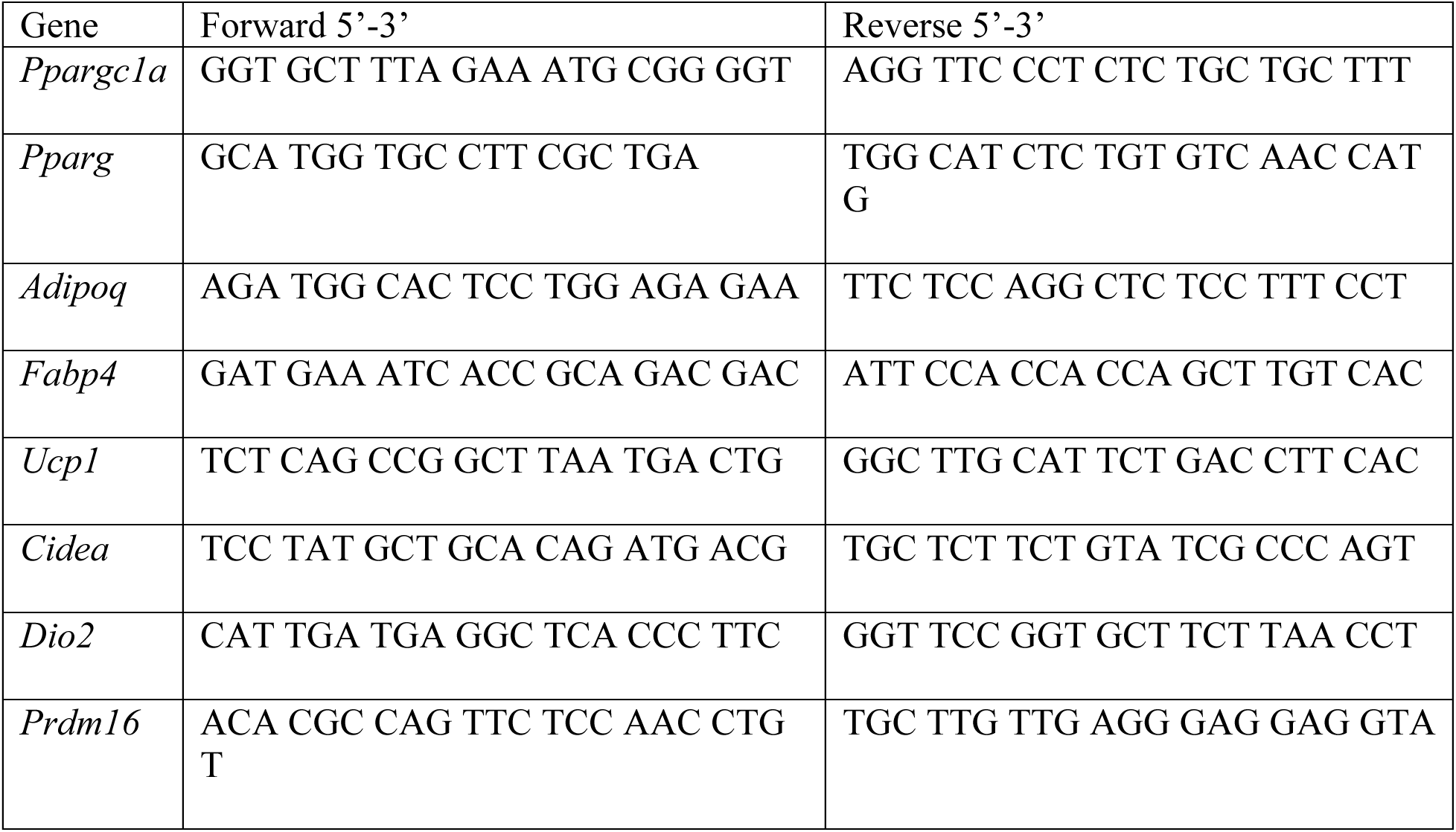
qPCR primer sequences used in Figure 2, Extended Data Figure 4.

